# SG-Seek: Sensitive and Efficient Protein Structure Search through a Superposition Graph

**DOI:** 10.64898/2026.12.19.775444

**Authors:** Chiyu Hao, Ziting Wang, Qiong Luo

**Affiliations:** Department of Computer Science and Engineering, The Hong Kong University of Science and Technology, Hong Kong SAR, China

**Keywords:** protein structure search, remote homology detection, structural alignment, graph-based index

## Abstract

**Motivation:** Structure databases now hold hundreds of millions of entries, too many to align a query with every structure, as exhaustive aligners do. Most database-search methods align only targets selected by comparing structural letters or embeddings; this selection can discard remote homologues, the main reason to search by structure. Large-scale search needs an efficient route to these homologues that does not depend on how similar their letters or embeddings are to the query.

**Results:** We present SG-Seek, which walks a two-level graph index built from superpositions among database structures: clusters of similar structures and edges between cluster representatives. The number of superpositions grows linearly with database size, and along the edges a query that matches one representative reaches remote homologues whose letters or embeddings do not resemble its own. We also introduce TED-G3D, a homology benchmark of up to five million domains with labels independent of the compared methods. On SCOP140, CATH and TED-G3D, SG-Seek was more accurate than the other database-search methods, with a mean *F*_max_ for fold-level relatives of 0.19 on TED-G3D 5M against Foldseek’s 0.02. On SCOP140 and CATH, it matched or exceeded the accuracy of exhaustive aligners at 12 to 780 times their speed.

**Availability and implementation:** The source code of SG-Seek is available at https://github.com/HCAHOI/SG-Seek; the version used in this study is archived at https://doi.org/10.5281/zenodo.25306398. TED-G3D and the processed benchmark datasets are available at https://doi.org/10.5281/zenodo.24297843.

## 1. Introduction

Searching for homologues is the primary way to annotate uncharacterised proteins. Significant similarity to a characterised protein indicates common ancestry and suggests a shared function (Pearson, 2013). While sequence similarity fades among remote homologues, protein structure diverges much more slowly during evolution. Structure search can therefore detect these distant relationships and annotate proteins that sequence search cannot (Illergård et al., 2009; van Kempen et al., 2024; Ruperti et al., 2023). With predicted structures, structure databases now cover nearly all known proteins. The AlphaFold Protein Structure Database (AFDB) holds more than 214 million (Jumper et al., 2021; Varadi et al., 2024), and the ESM Metagenomic Atlas contains more than 617 million (Lin et al., 2023). Clustering predicted structures has already revealed previously undescribed families, folds and superfamilies (Barrio-Hernandez et al., 2023; Durairaj et al., 2023). However, searching databases of this size while remaining sensitive to remote homologues has become a major computational challenge.

We present SG-Seek, a sensitive and efficient structure search method that walks a precomputed superposition graph of database structures. This graph records similarities measured by structural alignment, the most direct evidence of a structural relationship. Structural alignment superposes two structures and scores their fit by the TM-score (Zhang and Skolnick, 2004, 2005). The graph has two levels. At the cluster level, SG-Seek clusters database structures by TM-score, tying each structure to a representative. At the representative level, SG-Seek connects two representatives by an edge whenever a structure in one cluster, superposed onto the other representative during indexing, reaches a TM-score above the level expected by chance. During a search, a query that matches one representative reaches the members of that representative’s cluster and, along the edges, related clusters.

Structure search methods can be grouped into exhaustive aligners and database-search methods, to which SG-Seek belongs. Exhaustive aligners such as TM-align and Dali’s default search align a query with every target, i.e. every structure in the database. Although they remain among the most sensitive methods in fold-recognition benchmarks (Zhang and Skolnick, 2005; Holm, 2019; van Kempen et al., 2024), they scale poorly to large databases. Searching 100 million structures with a single query would take TM-align a month on one CPU core (van Kempen et al., 2024). GTalign accelerates structural alignment by orders of magnitude using GPUs (Margelevičius, 2024), but because it still aligns each query with every target, running a single query against the 214 million structures of the AFDB would take more than six hours on one GPU. In practice, tasks such as annotating a newly sequenced proteome require running tens of thousands of queries at once (Ruperti et al., 2023).

Even with GPU acceleration, exhaustive search at this scale remains out of reach. SG-Seek instead aligns each query with only thousands of targets out of millions.

Most database-search methods align only the targets that pass a prefilter, which compares a simplified representation of the query with those of all targets and keeps the most similar ones. This representation can be a string of structural letters, as in Foldseek and Reseek (van Kempen et al., 2024; Edgar, 2024), or a learned embedding of the structure or its sequence, as in Progres, SSAlign, TM-Vec, PLMSearch and Merizo-search (Greener and Jamali, 2025; Wang et al., 2026; Hamamsy et al., 2024; Liu et al., 2024; Kandathil et al., 2025). Such prefilters make search fast. Foldseek, for example, is four to five orders of magnitude faster than Dali and TM-align (van Kempen et al., 2024). However, any target ranked below the prefilter’s cutoff is discarded before alignment, regardless of its true structural similarity to the query. Remote homologues are the most likely to fall below this cutoff because their structural letters or embeddings are least similar to those of the query; relaxing the cutoff recovers some of them, but only at the cost of aligning many unrelated targets ranked above them. Dali’s knowledge-based search, its other mode and the closest to SG-Seek, instead finds entry points into a precomputed graph built from all-against-all alignments of the database structures and walks along it to explore the structural neighbours of initial hits (Holm, 2019, 2022). This graph, however, took decades to assemble for the Protein Data Bank and was still being built for the AFDB (Holm, 2022); building such a graph from scratch for 100 million structures would take TM-align 10,000 years on a 1,000-core cluster (van Kempen et al., 2024). SG-Seek builds its graph by superposing each new structure onto a fixed number of candidate representatives, so the number of superpositions grows only linearly with database size. It reaches remote homologues along the edges of its graph even when their letters or embeddings do not resemble the query’s.

Evaluating structure search for large databases requires benchmarks with millions of targets, as well as reference labels that do not depend on the methods compared. Standard benchmarks based on SCOPe and CATH (Chandonia et al., 2019; Sillitoe et al., 2021) contain only tens of thousands of targets. At a much larger scale, The Encyclopedia of Domains (TED) identifies nearly 365 million domains in the AFDB (Lau et al., 2024b), but its superfamily labels are assigned using Foldseek, one of the methods we aim to evaluate. To meet both requirements, we introduce TED-G3D, which evaluates homology search on sets of one million and five million TED domains whose labels come from Gene3D profile hidden Markov models (HMMs) (Lewis et al., 2018; Eddy, 2011). On three homology benchmarks, SCOP140 (Holm, 2019; Chandonia et al., 2019), CATH (Sillitoe et al., 2021) and TED-G3D, we compare SG-Seek with other database-search methods and with exhaustive aligners on homology retrieval. We also evaluate geometric retrieval, which finds the targets with the highest TM-scores, on PDB20 and AFDB590k (Margelevičius, 2024).

## 2. Methods

### Notation

We write *P* for a structure being added to the index, *R* for a cluster representative, *Q* for a query and *T* for a target. For a superposition of *Q* onto *T*, TM_*q*_ and TM_*t*_ denote the TM-scores normalised by the lengths of *Q* and *T*, TM_min_ is the smaller of the two and TM_avg_ is their mean.

### Workflow

SG-Seek builds an index once per database and searches it once per query (Fig. 1; circled numbers match those in the figure).

**Figure 1.**
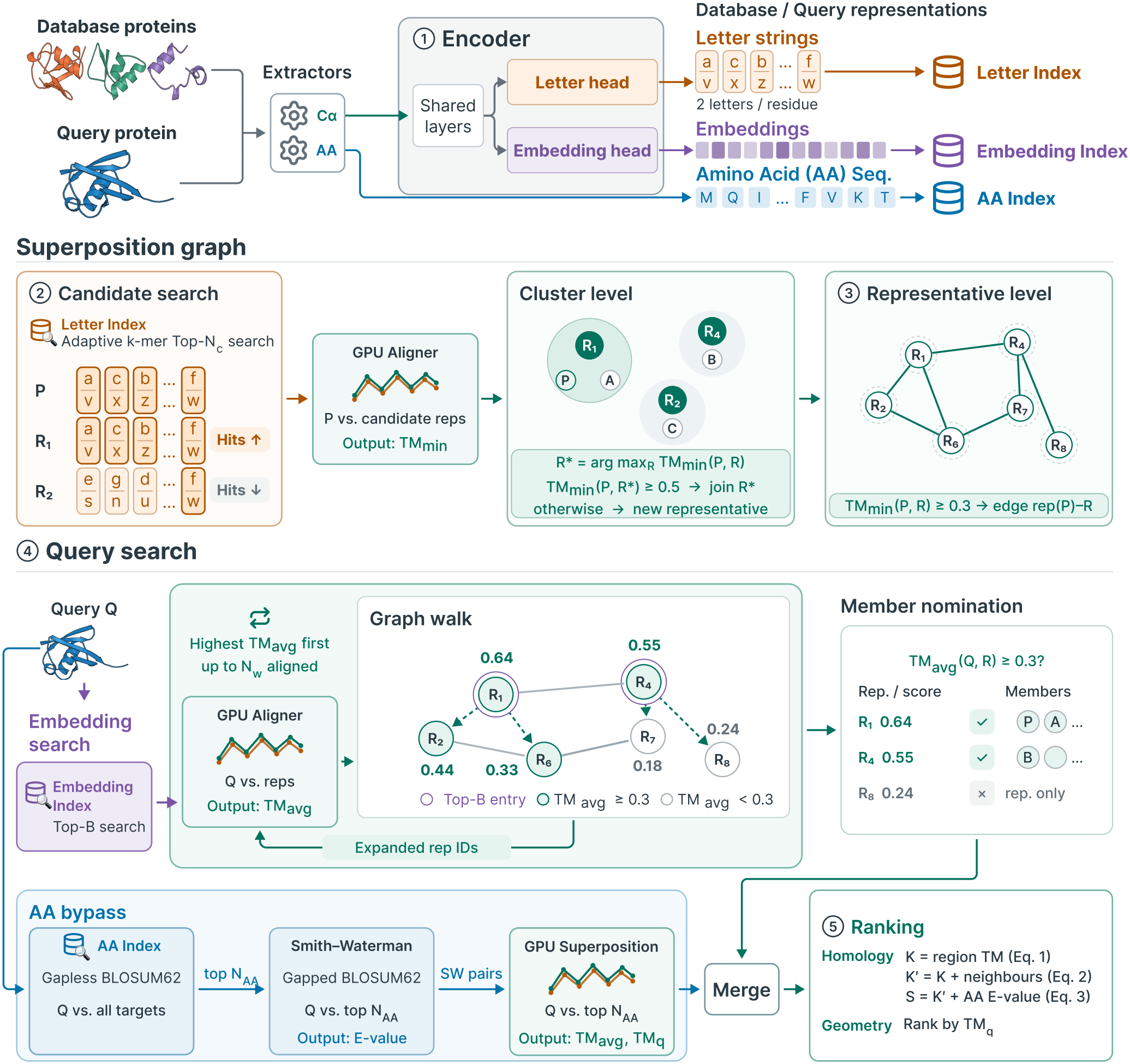
SG-Seek workflow. Top: database and query structures mapped to letters and embeddings, alongside their amino-acid (AA) sequences. Middle: superpositions computed during indexing build the two levels of the superposition graph (clusters and edges between cluster representatives). Bottom: the query enters the graph at representatives found by embedding search, a graph walk aligns their neighbours, and representatives that match the query nominate their cluster members; the AA bypass adds sequence hits. Structural and sequence hits are merged and ranked for the retrieval task. *Alt text:* Overview of SG-Seek. Flowchart in three bands showing how structures are encoded, how the two-level superposition graph is built and how a query searches it.

### Index construction

➀ A learned encoder maps each structure to structural letters and embeddings (Section 2.1). ➁ SG-Seek adds the database structures to the index in batches of *N*_b_ structures. Each new structure *P* is superposed onto *N*_c_ candidate representatives selected from those already in the index by *k*-mer matches between letter strings. Then *P* joins the cluster of the best candidate representative or starts a new cluster; these clusters form the cluster level of the superposition graph (Section 2.3). ➂ SG-Seek reuses the superpositions computed for clustering to connect representatives by edges, which form the representative level.

### Search

➃ *Q* enters the graph at the *B* representatives most similar to *Q* by embedding. Then a graph walk aligns their neighbours, up to *N*_w_ in total. Aligned representatives with TM_avg_(*Q, R*) ≥ 0.3 nominate the members of their clusters (Section 2.4). In parallel, the amino-acid (AA) bypass adds up to *N*_AA_ close homologues found by sequence (Section 2.5). ➄ Structural and sequence hits are ranked together (Section 2.6). Supplementary Section S1.4 gives the values of SG-Seek’s hyperparameters and how they were chosen.

### 2.1. Encoder, structural letters and embeddings

Both index construction and search need a fast way to compare structures before superposing them: construction to pick candidate representatives for a new structure, and search to choose where to enter the graph. SG-Seek uses a single learned encoder for both. It reads only C*α* coordinates and uses two shared layers to describe each residue by its surroundings. The resulting residue representations feed two heads, so one pass produces both letters and embeddings. The encoder, including both heads, has about 0.38 million parameters (Supplementary Section S1).

The letter head maps every residue to two letters, one from each of two 76-state alphabets, turning each structure into two parallel letter strings. It is trained so that *k*-mers at structurally aligned positions are identical far more often than random pairs of *k*-mers, the property that *k*-mer matching relies on. By counting aligned residues in homologous pairs, we also obtain substitution matrices that score alignments of these letters. The letters thus serve two roles: their *k*-mer matches select candidate representatives during index construction, and their alignments provide initial residue correspondences for every superposition computed by the GPU aligner (Section 2.2; Supplementary Section S1).

The embedding head pools the residue representations by attention into one 128-dimensional unit vector per chain or segment (Section 2.3); the head is trained with a TM-score-weighted contrastive loss (van den Oord et al., 2018). Embeddings score the query against every representative and its segments in one batched pass on the GPU.

#### Training data

We trained the encoder without classification labels on a pool of 302,912 AFDB50 structures (Varadi et al., 2024; Barrio-Hernandez et al., 2023). To keep the training data apart from the test sets, we removed from the pool every structure of the same protein as a test structure. We also removed every pool structure that Foldseek matched, with an *E*-value *≤* 10^−3^ or a TM-score *≥* 0.5, to a query of any test set or to a target of any test set other than TED-G3D and AFDB590k. For the millions of AFDB targets in these two sets, this similarity filter would have removed most of the pool. Supplementary Section S1 describes both filters and gives the number of test structures in each learned method’s training data.

### 2.2. GPU alignment

Except in the AA bypass (Section 2.5), every superposition in index construction and search is computed by one GPU aligner in two steps. First, a coarse alignment adapted from Foldseek (van Kempen et al., 2024) produces initial residue correspondences through a Smith–Waterman alignment (Smith and Waterman, 1981) of the two structures’ learned letters, scored with the substitution matrices of Section 2.1 in place of Foldseek’s substitution matrix for its structural letters, alongside BLOSUM62 for the amino acids (Henikoff and Henikoff, 1992). Next, a refinement step adapted from GTalign (Margelevičius, 2024) improves these correspondences by superposition. Because the coarse alignment already provides a starting point, the refinement skips GTalign’s search over a grid of alignment fragments and runs a fixed number of TM-score-weighted superposition iterations from the coarse alignment and its two halves (Supplementary Section S1). The fixed iteration count gives every pair in a GPU batch the same work, which suits GPU threads.

### 2.3. Superposition graph

#### Cluster level

For each new structure *P*, adaptive-length *k*-mer matches between learned-letter strings (Steinegger and Söding, 2017) rank the existing representatives, and the GPU aligner superposes *P* onto the *N*_c_ highest-ranked ones that are at most twice as long as *P* (Supplementary Section S1). Let *R*^*^ be the representative among these *N*_c_ candidates with the highest TM_min_(*P, R*). If TM_min_(*P, R*^*^) is at least 0.5, a level that usually indicates the same fold (Xu and Zhang, 2010), *P* joins *R*^*^’s cluster; otherwise, *P* starts a new cluster. Requiring both length-normalised TM-scores to reach 0.5 makes a member and its representative match across much of both structures rather than in a single domain. Within each cluster, members are grouped further around sub-representatives at TM_min_ *≥* 0.8, so that members can approximately share their sub-representative’s alignment to the query instead of being aligned one by one (Section 2.4; Supplementary Section S1).

#### Representative level

Two representatives are connected by an edge if a structure in one cluster, superposed onto the other representative during clustering, reaches TM_min_ *≥* 0.3. Random structure pairs reach this score with a probability of only about 0.2% under the extreme-value distribution of Section 2.6 (Xu and Zhang, 2010), so an edge records a similarity above chance level, even one below the clustering threshold of 0.5. To help a search choose where to enter the graph, the index also stores an embedding for each representative and for each segment obtained by normalised cuts (Shi and Malik, 2000) of the C*α* contact map. Through these segment embeddings, a query that resembles a single domain can still select a multi-domain representative (Supplementary Section S1).

### 2.4. Graph walk

A search enters the graph at its *B* entry representatives, the representatives most similar to *Q* by embedding. A representative’s similarity is the highest cosine similarity between *Q*’s whole-chain embedding and the representative’s whole-chain and segment embeddings. The GPU aligner superposes *Q* onto these *B* representatives and scores each by TM_avg_(*Q, R*). Unlike TM_min_, this score does not discard a representative that matches only part of a longer query. From there, a best-first graph walk aligns up to *N*_w_ further representatives. In each round, the walk selects the aligned representatives with the highest TM_avg_, and the GPU aligner superposes *Q* onto their unaligned neighbours; the walk ends early if no unaligned neighbour remains.

The search returns hits, each with a score. Every aligned representative is a structural hit, and one with TM_avg_ *≥* 0.3 also nominates its cluster members, which become structural hits too; the search thus descends from the representative level to the cluster level. For homology retrieval, nominated members inherit the alignment of their sub-representative; for geometric retrieval, which ranks hits by each target’s own TM_*q*_, the GPU aligner superposes *Q* onto every nominated member (Supplementary Section S1).

### 2.5. AA bypass

Alongside the graph walk, the AA bypass scans the amino-acid sequences of all targets to find close homologues, regardless of which representatives the walk reaches within its budget, and to contribute sequence evidence to the ranking (Section 2.6). It works in three steps. First, a gapless BLOSUM62 scan of every target’s amino-acid sequence on the GPU keeps the best-scoring targets above 30 half-bits (the default cutoff of Foldseek’s ungapped prefilter (van Kempen et al., 2024)), up to *N*_AA_ of them. Second, gapped Smith–Waterman (Smith and Waterman, 1981) aligns *Q*’s sequence with the sequence of each target and gives the alignment’s *E*-value. Third, the GPU superposes *Q* onto each target using the residue pairs of this alignment to obtain the TM-scores, without the GPU aligner’s coarse alignment and refinement. All of these targets become sequence hits; a target reached both through the graph and by the AA bypass becomes one hit that carries both kinds of evidence (Section 2.6).

### 2.6. Ranking

A query often matches a single domain of a longer target, which lowers the target-normalised TM-score even when the match is close. SG-Seek therefore normalises the target-side score over the matched region, much as SP-score normalises by an effective alignment length (Yang et al., 2012). For a hit *T* of *Q*, let *L*_*t*_ be the target length, *C*_*t*_ the target residues that are aligned or lie within 8 Å (a common residue contact distance) of an aligned residue, and *ρ*_*t*_ = |*C*_*t*_|*/L*_*t*_:

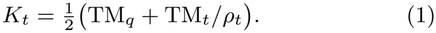

A hit *T* that aligns weakly to *Q* may have been superposed during clustering with another hit *U* that matches *Q* well; as in intermediate sequence search (Park et al., 1997), *T* then borrows score from *U*, up to the score of the superposition connecting them and in proportion to *ρ*_*t*_:

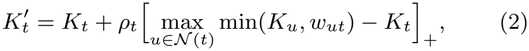

where [*z*]_+_ = max(0, *z*), *N* (*t*) is the set of hits superposed with *T* during clustering, and *w*_*ut*_ is the TM_avg_ of the clustering superposition between *U* and *T*. Finally, structural and sequence evidence are expressed as expected numbers of chance hits on a common logarithmic scale and added, as if independent:

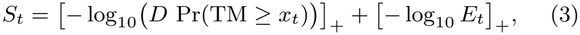

where 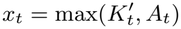, *D* is the number of targets, Pr(TM *≥ x*) is the extreme-value distribution of TM-scores between random structures (Xu and Zhang, 2010), *E*_*t*_ is the *E*-value of the hit’s AA alignment and *A*_*t*_ the TM_avg_ of the superposition on that alignment (Section 2.5; *A*_*t*_ is zero for a hit without an AA alignment). Hits are ranked by *S*_*t*_, with ties broken by 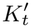 Supplementary Section S1.4 gives the distribution and the *E*-value computation. For geometric retrieval, SG-Seek ranks all hits by TM_*q*_.

### 2.7. TED-G3D benchmark

TED-G3D tests large-scale homology retrieval using labels assigned independently of the evaluated methods. The 1M set contains 1,007,630 TED domains (Lau et al., 2024b,a) from AFDB Swiss-Prot chains, and the 5M set adds 3,992,370 TED domains from AFDB50. We labelled these domains with CATH superfamilies using Gene3D (Lewis et al., 2018) (Supplementary Section S2).

TED-G3D uses 550 queries from CATH v4.4, one per superfamily, and is scored at two levels. For a query, a labelled target is a superfamily positive if it shares the query’s C.A.T.H code, a topology positive if it shares C.A.T but not H (the query’s fold without evidence of common ancestry) and a false positive if its topology differs. Because Gene3D labels capture only relationships detectable by sequence profiles, some unlabelled targets may be remote homologues; we nevertheless count hits to them as false positives, which can only lower each method’s *F*_max_ (Section 2.8; Supplementary Section S3).

### 2.8. Experimental setup

#### Datasets

We evaluated homology retrieval on SCOP140 (Holm, 2019; Chandonia et al., 2019), CATH S40 (Sillitoe et al., 2021) and TED-G3D (Section 2.7), geometric retrieval on AFDB590k and PDB20 (Margelevičius, 2024), and alignment quality on HOMSTRAD (Mizuguchi et al., 1998) (Supplementary Section S6); Supplementary Table S2 lists their sizes and scored levels.

#### Evaluation metrics

Homology retrieval. For each query, *F*_max_ is the highest F1-score over all prefixes of its ranked hit list, and the end of the best prefix is the query’s *F*_max_ cutoff; we report the mean over queries. We compute this mean at each classification level (Supplementary Section S3; Section S4.2 also reports every method’s sensitivity up to the first false positive). Geometric retrieval. We report the summed TM_*q*_ of each method’s top 30,000 alignments on PDB20, as in GTalign’s evaluation (Margelevičius, 2024), and precision at 10 (P@10) on AFDB590k (Liu et al., 2024) (Supplementary Section S3). Confidence intervals for metric differences come from paired bootstrap resampling over queries.

#### Methods under comparison

We compared SG-Seek against five database-search methods: GPU Foldseek (van Kempen et al., 2024; Kallenborn et al., 2025), Reseek (Edgar, 2024), SSAlign (Wang et al., 2026), PLMSearch (Liu et al., 2024) and TM-Vec (Hamamsy et al., 2024). We ran Foldseek and its cluster search (Foldseek cluster), which searches the representatives of Foldseek’s structure clusters and then their members. We also evaluated three exhaustive aligners: GTalign (Margelevičius, 2024), TM-align (Zhang and Skolnick, 2005) and Dali (Holm, 2019), including its hierarchical search (Supplementary Section S3) but not its knowledge-based search, which would have to align every pair of structures in a benchmark database to build its neighbour graph. Several baselines were trained on data overlapping our benchmarks; this overlap may give those baselines an advantage (Supplementary Section S1), and where a setting had to be chosen, we chose it in favour of the baselines (Supplementary Section S3). Supplementary Section S5 reports an ablation study of SG-Seek’s components. In the standard setting, SG-Seek uses *B* = 1000, and its search curves in Figs 2 and 3 vary *B* from 250 to 4000.

**Figure 2.**
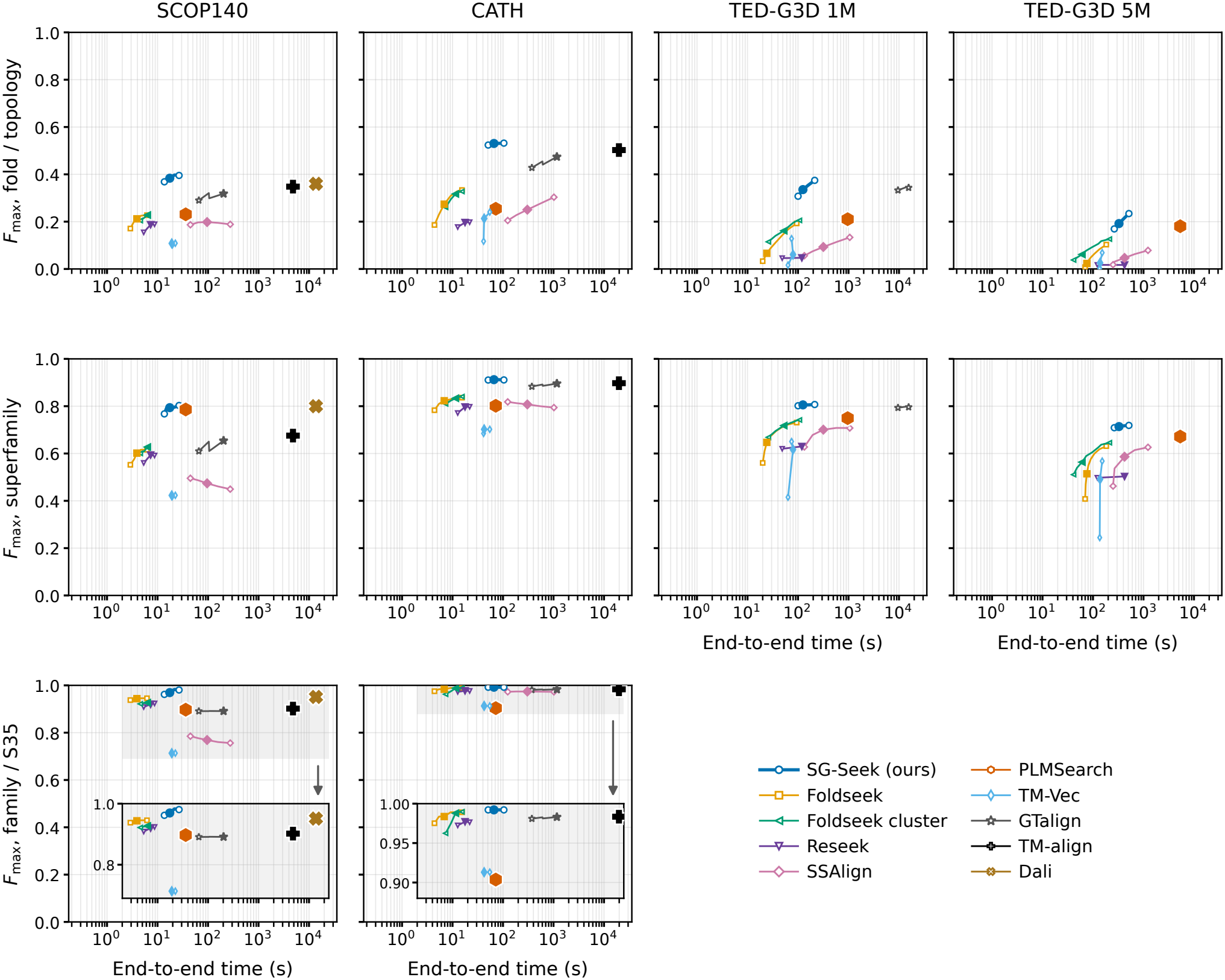
Homology retrieval accuracy against end-to-end search time. Each line joins the settings of one method, plotted as mean per-query *F*_max_ against the end-to-end search time of all queries; hollow markers indicate its fastest and slowest settings and filled markers its standard setting. In the third row, the shaded band at the top of each panel is magnified in the inset below it. We omit settings that did not change any score and runs that exceeded the 8 h limit. Supplementary Table S4 lists the values at the standard settings, including those of Dali’s hierarchical search, which nearly coincides with Dali on SCOP140 and is not plotted. *Alt text:* Line plots of mean *F*_max_ against search time for each benchmark and classification level; SG-Seek’s curves lie above those of the other database-search methods.

**Figure 3.**
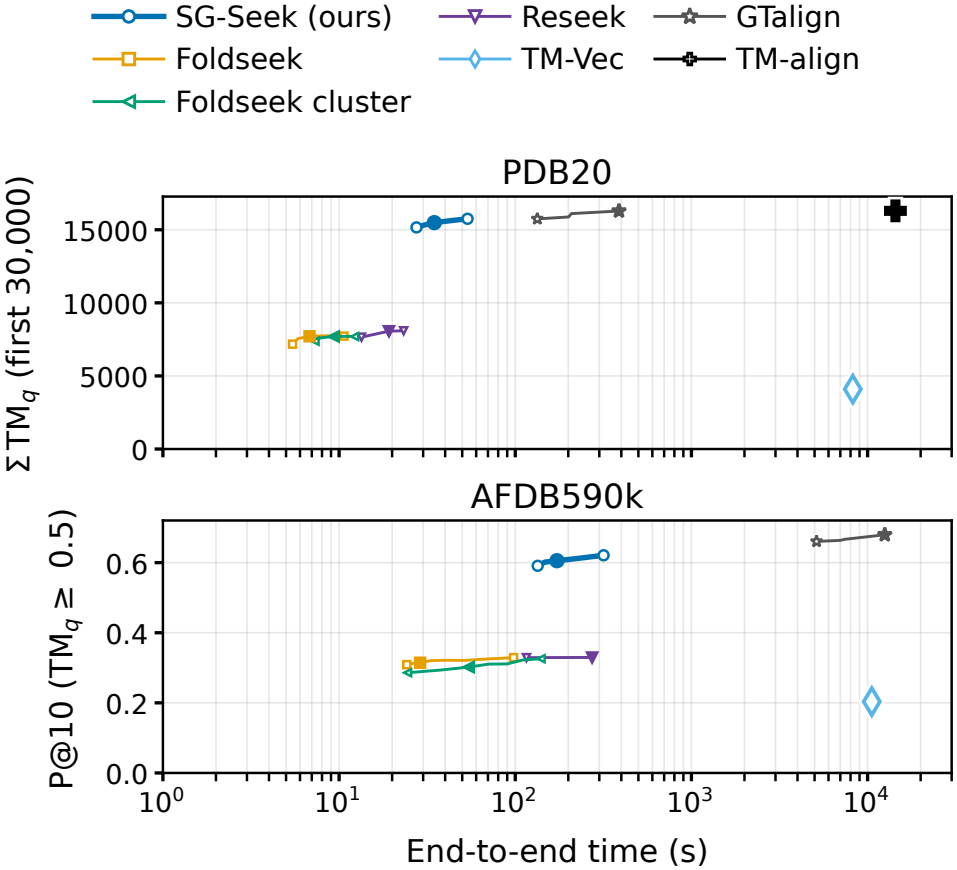
Geometric retrieval quality and search time. Quality is summed TM_*q*_ on PDB20 (top) and P@10 on AFDB590k (bottom; the fraction of each query’s first ten hits with TM_*q*_ *≥* 0.5, averaged over the 200 queries). Each line joins the settings of one method; hollow markers indicate its fastest and slowest settings and filled markers its standard setting. Runs that exceeded the 8 h limit are omitted. TM-Vec’s hits are aligned by DeepBLAST, its authors’ aligner; SSAlign and PLMSearch report no alignments and are not shown (Supplementary Section S3). *Alt text:* Line plots of retrieval quality against search time on PDB20 and AFDB590k; SG-Seek approaches GTalign’s quality at a fraction of its time.

#### Machine configuration and timing

All benchmarks ran on a single node; every run had 64 CPU threads, and GPU methods used one Tesla V100 GPU (Supplementary Section S3). Search time is the wall-clock time from loading the model and index, through processing the queries, to writing all results, with a limit of 8 h per search.

## 3. Results

### 3.1. SG-Seek recovers remote homologues and fold-level relatives that prefilters discard

At the standard settings, SG-Seek had higher mean *F*_max_ than every other database-search method at every evaluated classification level (Fig. 2). At each level, it exceeded the second-best method by 0.004 to 0.21; only the three smallest differences were not significant.

To find where prefilter-based methods lose homologues, we examined Foldseek, a widely used database-search tool, as a representative case. On TED-G3D 1M, Foldseek’s prefilter excluded on average 35.8% of each query’s superfamily positives (its homologues) and 92.3% of its topology positives (which share its fold), while SG-Seek did not discard targets by a simple comparison with the query. As a result, Foldseek recovered 61.2% and 6.2% of these positives and SG-Seek 85.3% and 40.5%, counting a positive as recovered if it was ranked above the query’s *F*_max_ cutoff. SG-Seek’s lead over Foldseek arises before alignment.

In the trade-off between accuracy and search time, SG-Seek’s searches took longer than Foldseek’s, but no evaluated database-search method reached SG-Seek’s *F*_max_ at any level, even when given at least as much time. At its standard setting, SG-Seek searched the 550 TED-G3D 1M queries in 125 s, against 24.1 s for Foldseek. Among Foldseek and Foldseek cluster settings with varying numbers of candidates passed from the prefilter to alignment, the best that finished within SG-Seek’s 125 s scored 0.13–0.14 below SG-Seek at the topology level. On the 5M set, SG-Seek reached a topology-level *F*_max_ of 0.19, against 0.02 for Foldseek. PLMSearch was the second-best method, with topology-level *F*_max_ of 0.21 and 0.18 on the 1M and 5M sets against SG-Seek’s 0.34 and 0.19, but took 7.7 and 16 times as long as SG-Seek (962 and 5,334 s). This is because it scores every target for each query; on the 5M set, its target embeddings also exceeded GPU memory, so its similarity step ran on the CPU.

SG-Seek’s lead did not depend on the accuracy measure. By sensitivity up to the first false positive, the measure of Foldseek’s benchmark, SG-Seek also ranked first among the database-search methods at every level of SCOP140 and CATH except the SCOP140 superfamily level, where PLMSearch was higher but not significantly (Supplementary Section S4.2).

### 3.2. SG-Seek outperforms exhaustive aligners in most comparisons, at lower cost

To test whether SG-Seek loses accuracy by aligning only part of the database, we compared it with the exhaustive aligners, which align the query with every target. On SCOP140 and CATH, SG-Seek’s mean *F*_max_ was significantly higher than that of standard GTalign and TM-align at most levels. It did not differ significantly from Dali’s at any level of SCOP140; on CATH, Dali exceeded the 8 h limit. No exhaustive aligner was significantly more accurate than SG-Seek at any level (Fig. 2).

Part of SG-Seek’s lead comes from how it ranks hits (Section 2.6). GTalign and TM-align rank hits by TM_avg_. On SCOP140, ranking SG-Seek’s own alignments by Eqs. 1 and 2 instead of by TM_avg_ raised its superfamily-level *F*_max_ by 0.136 (Supplementary Section S5).

SG-Seek was also faster than the exhaustive aligners. They took 12 to 780 times as long on SCOP140 and CATH (203 s to 5.5 h, against SG-Seek’s 17.5 and 66.1 s; Fig. 2). GTalign, TM-align and Dali all exceeded the 8 h limit on TED-G3D. On TED-G3D 1M, GTalign’s faster settings finished within the limit and reached topology-level *F*_max_ of 0.333–0.349, within the range of SG-Seek’s *F*_max_ at *B* = 250–4000, but took at least 40 times as long as SG-Seek at every value of *B* in this range.

### 3.3. SG-Seek scales to millions of targets

SG-Seek’s search time scaled sublinearly with the number of targets. From TED-G3D 1M to 5M, with five times as many targets, its search time for the 550 queries grew from 125 s to 327 s (2.6 times; Fig. 2), and its structural alignments per query only doubled, from 5,745 to 11,435, or 0.57% and 0.23% of the targets. Foldseek’s search time grew from 24.1 s to 75.7 s (3.1 times), a larger factor than SG-Seek’s.

SG-Seek’s index is built once per database. It took 8.9 and 10.4 times as long to build as Foldseek’s database on the 1M and 5M sets (463 and 2,550 s, against 51.9 and 245 s). Foldseek cluster’s index took less time to build than SG-Seek’s on the 1M set (130 s) but more on the 5M set (3,817 s). Each embedding-based method needed more than 8 h to build its index; for SSAlign and PLMSearch, an estimated 12–13 h on the 1M set and 59–66 h on the 5M set (Supplementary Section S4.3).

SG-Seek’s construction cost grows linearly with database size, because it superposes each structure onto a fixed number *N*_c_ of candidate representatives. With *N*_c_ = 10, SG-Seek performed 10.0 and 50.0 million superpositions on the 1M and 5M sets; the superpositions on the 1M set took 183 s on one GPU. At that rate, superposing each structure of the 1M set onto every representative already in the index that is at most twice as long would take 7.0 GPU-days. Superposing all pairs of structures in the 1M set, the all-against-all alignment on which Dali’s knowledge-based search is built, would take 107.5 GPU-days.

The construction cost depends mainly on two factors: the number of superpositions and the cost of each. First, the number grows in proportion to *N*_c_, which trades construction cost for accuracy. At the same *B*, increasing *N*_c_ from 10 to 100 raised topology-level *F*_max_ on TED-G3D 1M by 0.057 to 0.073 but superfamily-level *F*_max_ by at most 0.004, while the search took 1.8 to 1.9 times as long (Supplementary Fig. S1). Second, each superposition is cheaper than in GTalign, because SG-Seek refines from the coarse alignment of Section 2.2 rather than searching a grid of fragments; this cut the construction superposition time on the 1M set from 271 to 183 s and the search time at *B* = 1000 from 164 to 125 s, with no significant difference in *F*_max_ (Supplementary Section S4.5).

### 3.4. SG-Seek approaches exhaustive geometric retrieval at a fraction of GTalign’s time

Geometric retrieval asks for the targets with the highest TM_*q*_ to the query, whether or not they share its classification. Exhaustive aligners, which align every target, are the reference for this task. On PDB20, SG-Seek recovered 95% of standard GTalign’s summed TM_*q*_ in 35 s at *B* = 1000, against GTalign’s 388 s (Fig. 3). GTalign’s faster settings recovered 97–99% but took at least 2.4 times as long as SG-Seek’s slowest setting. TM-align scored less than 0.1% above standard GTalign but took 410 times as long as SG-Seek; Dali exceeded the 8 h limit. Among the other database-search methods, Foldseek, Foldseek cluster and Reseek recovered only 47–50% of GTalign’s score at their best settings.

On AFDB590k, SG-Seek reached a P@10 of 0.606 in 172 s. Standard GTalign scored 0.074 higher, but GTalign’s standard and faster settings took 30–73 times as long; TM-align and Dali exceeded the 8 h limit. Foldseek, Foldseek cluster and Reseek reached 0.302–0.330.

The remaining gap to GTalign lies in candidate selection rather than alignment. On HOMSTRAD, where every target is a candidate, SG-Seek’s alignments differed from those of GTalign and TM-align by at most 0.004 in how closely they matched HOMSTRAD’s expert-curated alignments (Supplementary Section S6).

## 4. Discussion

SG-Seek’s superposition graph changes where remote homologues are lost. A prefilter compares structural letters or embeddings and passes only the most similar targets to alignment. Remote homologues can look dissimilar in these representations and are then discarded before alignment. SG-Seek instead reaches candidates through its superposition graph. A remote homologue can thus still be reached through a representative that matches the query. TED-G3D, whose labels are independent of the evaluated methods, made it possible to compare SG-Seek with other database-search methods on millions of targets.

Dali’s knowledge-based search also walks a precomputed graph of structural similarities, but its graph requires all-against-all alignments, which have been computed only for the PDB. SG-Seek instead builds its graph from the superpositions computed during clustering, a fixed number per structure. Its construction cost therefore grows only linearly with database size, so the graph can be built for any database (Section 3.3). Although it aligned only part of the database, SG-Seek was as accurate as or more accurate than the exhaustive aligners, which align every target. On the benchmarks where they finished, its mean *F*_max_ was significantly higher than that of GTalign and TM-align at most levels and never significantly lower, at a fraction of their search time (Section 3.2).

In geometric retrieval, exhaustive aligners still find structurally similar targets that SG-Seek’s candidate selection misses (Section 3.4). Recovering these targets while keeping the number of superpositions linear in database size is the next step.

## Author contributions

Chiyu Hao (Conceptualization, Data curation, Formal analysis, Investigation, Methodology [lead], Software, Validation, Visualization, Writing—original draft, Writing—review & editing [lead]), Ziting Wang (Validation [supporting], Writing— review & editing [supporting]), and Qiong Luo (Funding acquisition, Supervision, Writing—review & editing [supporting]).

## Conflict of interest

None declared.

## Funding

This work was supported by the Research Grants Council of Hong Kong under the General Research Fund [grant number 16209625].

## Data availability

The source code of SG-Seek is available at https://github.com/HCAHOI/SG-Seek; the version used in this study is archived at https://doi.org/10.5281/zenodo.25306398. The processed datasets, the encoder’s training data and the values of every table and figure are available from Zenodo (Hao et al., 2026). They were derived from SCOP140 (Holm and Liu, 2026), CATH v4.4.0 (The CATH team, 2025), GTalign’s PDB20 lists (Margelevičius, 2024) with PDB structures (Berman et al., 2000), TED (Lau et al., 2024a), Gene3D v21.0.1 (The CATH team, 2020), AFDB v6 (EMBL-EBI and Google DeepMind, 2025) and HOMSTRAD (Mizuguchi et al., 1998).

## Notes

https://github.com/HCAHOI/SG-Seek

https://doi.org/10.5281/zenodo.25306398

https://doi.org/10.5281/zenodo.24297843

### Competing Interest Statement

The authors have declared no competing interest.

## References

I. Barrio-Hernandez, J. Yeo, J. Jänes, M. Mirdita, C. L. M. Gilchrist, T. Wein, M. Varadi, S. Velankar, P. Beltrao, and M. Steinegger. Clustering predicted structures at the scale of the known protein universe. Nature, 622(7983):637–645, 2023. doi: 10.1038/s41586-023-06510-w.

H. M. Berman, J. Westbrook, Z. Feng, G. Gilliland, T. N. Bhat, H. Weissig, I. N. Shindyalov, and P. E. Bourne. The Protein Data Bank. Nucleic Acids Research, 28(1):235–242, 2000. doi: 10.1093/nar/28.1.235.

J.-M. Chandonia, N. K. Fox, and S. E. Brenner. SCOPe: classification of large macromolecular structures in the structural classification of proteins—extended database. Nucleic Acids Research, 47(D1):D475–D481, 2019. doi: 10.1093/nar/gky1134.

J. Durairaj, A. M. Waterhouse, T. Mets, T. Brodiazhenko, M. Abdullah, G. Studer, G. Tauriello, M. Akdel, A. Andreeva, A. Bateman, T. Tenson, V. Hauryliuk, T. Schwede, and J. Pereira. Uncovering new families and folds in the natural protein universe. Nature, 622(7983):646–653, 2023. doi: 10.1038/s41586-023-06622-3.

S. R. Eddy. Accelerated profile HMM searches. PLoS Computational Biology, 7(10):e1002195, 2011. doi: 10.1371/journal.pcbi.1002195.

R. C. Edgar. Protein structure alignment by Reseek improves sensitivity to remote homologs. Bioinformatics, 40(11): btae687, 2024. doi: 10.1093/bioinformatics/btae687.

EMBL-EBI and Google DeepMind. [dataset] AlphaFold Protein Structure Database v6. EMBL-EBI, https://ftp.ebi.ac.uk/pub/databases/alphafold/, 2025.

J. G. Greener and K. Jamali. Fast protein structure searching using structure graph embeddings. Bioinformatics Advances, 5(1):vbaf042, 2025. doi: 10.1093/bioadv/vbaf042.

T. Hamamsy, J. T. Morton, R. Blackwell, D. Berenberg, N. Carriero, V. Gligorijevic, C. E. M. Strauss, J. K. Leman, K. Cho, and R. Bonneau. Protein remote homology detection and structural alignment using deep learning. Nature Biotechnology, 42(6):975–985, 2024. doi: 10.1038/s41587-023-01917-2.

C. Hao, Z. Wang, and Q. Luo. [dataset] TED-G3D and processed benchmark data for SG-Seek. Zenodo, 2026. doi: 10.5281/zenodo.24297843.

S. Henikoff and J. G. Henikoff. Amino acid substitution matrices from protein blocks. Proceedings of the National Academy of Sciences, 89(22):10915–10919, 1992. doi: 10.1073/pnas.89.22.10915.

L. Holm. Benchmarking fold detection by DaliLite v.5. Bioinformatics, 35(24):5326–5327, 2019. doi: 10.1093/bioinformatics/btz536.

L. Holm. Dali server: structural unification of protein families. Nucleic Acids Research, 50(W1):W210–W215, 2022. doi: 10.1093/nar/gkac387.

L. Holm and H. Liu. [dataset] Benchmark data for DaliLite v.5 fold detection evaluation. Zenodo, 2026. doi: 10.5281/zenodo.20432606.

K. Illergård, D. H. Ardell, and A. Elofsson. Structure is three to ten times more conserved than sequence—A study of structural response in protein cores. Proteins: Structure, Function, and Bioinformatics, 77(3):499–508, 2009. doi: 10.1002/prot.22458.

J. Jumper, R. Evans, A. Pritzel, T. Green, M. Figurnov, O. Ronneberger, K. Tunyasuvunakool, R. Bates, A. Žídek, A. Potapenko, A. Bridgland, C. Meyer, S. A. A. Kohl, A. J. Ballard, A. Cowie, B. Romera-Paredes, S. Nikolov, R. Jain, J. Adler, T. Back, S. Petersen, D. Reiman, E. Clancy, M. Zielinski, M. Steinegger, M. Pacholska, T. Berghammer, S. Bodenstein, D. Silver, O. Vinyals, A. W. Senior, K. Kavukcuoglu, P. Kohli, and D. Hassabis. Highly accurate protein structure prediction with AlphaFold. Nature, 596 (7873):583–589, 2021. doi: 10.1038/s41586-021-03819-2.

F. Kallenborn, A. Chacon, C. Hundt, H. Sirelkhatim, K. Didi, S. Cha, C. Dallago, M. Mirdita, B. Schmidt, and M. Steinegger. GPU-accelerated homology search with MMseqs2. Nature Methods, 22(10):2024–2027, 2025. doi: 10.1038/s41592-025-02819-8.

S. M. Kandathil, A. M. Lau, D. W. A. Buchan, and D. T. Jones. Foldclass and Merizo-search: scalable structural similarity search for single- and multi-domain proteins using geometric learning. Bioinformatics, 41(5):btaf277, 2025. doi: 10.1093/bioinformatics/btaf277.

A. Lau, N. Bordin, S. Kandathil, I. Sillitoe, V. Waman, J. Wells, C. Orengo, and D. T. Jones. [dataset] The Encyclopedia of Domains (TED) structural domains assignments for AlphaFold Database v4. Zenodo, 2024a. doi: 10.5281/zenodo.13908086.

A. M. Lau, N. Bordin, S. M. Kandathil, I. Sillitoe, V. P. Waman, J. Wells, C. A. Orengo, and D. T. Jones. Exploring structural diversity across the protein universe with The Encyclopedia of Domains. Science, 386(6721):eadq4946, 2024b. doi: 10.1126/science.adq4946.

T. E. Lewis, I. Sillitoe, N. Dawson, S. D. Lam, T. Clarke, D. Lee, C. Orengo, and J. Lees. Gene3D: extensive prediction of globular domains in proteins. Nucleic Acids Research, 46(D1): D435–D439, 2018. doi: 10.1093/nar/gkx1069.

Z. Lin, H. Akin, R. Rao, B. Hie, Z. Zhu, W. Lu, N. Smetanin, R. Verkuil, O. Kabeli, Y. Shmueli, A. dos Santos Costa, M. Fazel-Zarandi, T. Sercu, S. Candido, and A. Rives. Evolutionary-scale prediction of atomic-level protein structure with a language model. Science, 379(6637):1123–1130, 2023. doi: 10.1126/science.ade2574.

W. Liu, Z. Wang, R. You, C. Xie, H. Wei, Y. Xiong, J. Yang, and S. Zhu. PLMSearch: protein language model powers accurate and fast sequence search for remote homology. Nature Communications, 15(1):2775, 2024. doi: 10.1038/s41467-024-46808-5.

M. Margelevičius. GTalign: spatial index-driven protein structure alignment, superposition, and search. Nature Communications, 15(1):7305, 2024. doi: 10.1038/s41467-024-51669-z.

K. Mizuguchi, C. M. Deane, T. L. Blundell, and J. P. Overington. HOMSTRAD: a database of protein structure alignments for homologous families. Protein Science, 7(11): 2469–2471, 1998. doi: 10.1002/pro.5560071126.

J. Park, S. A. Teichmann, T. Hubbard, and C. Chothia. Intermediate sequences increase the detection of homology between sequences. Journal of Molecular Biology, 273(1): 349–354, 1997. doi: 10.1006/jmbi.1997.1288.

W. R. Pearson. An introduction to sequence similarity (“homology”) searching. Current Protocols in Bioinformatics, 42(1):3.1.1–3.1.8, 2013. doi: 10.1002/0471250953.bi0301s42.

F. Ruperti, N. Papadopoulos, J. M. Musser, M. Mirdita, M. Steinegger, and D. Arendt. Cross-phyla protein annotation by structural prediction and alignment. Genome Biology, 24 (1):113, 2023. doi: 10.1186/s13059-023-02942-9.

J. Shi and J. Malik. Normalized cuts and image segmentation. IEEE Transactions on Pattern Analysis and Machine Intelligence, 22(8):888–905, 2000. doi: 10.1109/34.868688.

I. Sillitoe, N. Bordin, N. Dawson, V. P. Waman, P. Ashford, H. M. Scholes, C. S. M. Pang, L. Woodridge, C. Rauer, N. Sen, M. Abbasian, S. Le Cornu, S. D. Lam, K. Berka, I. H. Varekova, R. Svobodova, J. Lees, and C. A. Orengo. CATH: increased structural coverage of functional space. Nucleic Acids Research, 49(D1):D266–D273, 2021. doi: 10.1093/nar/gkaa1079.

T. F. Smith and M. S. Waterman. Identification of common molecular subsequences. Journal of Molecular Biology, 147 (1):195–197, 1981. doi: 10.1016/0022-2836(81)90087-5.

M. Steinegger and J. Söding. MMseqs2 enables sensitive protein sequence searching for the analysis of massive data sets. Nature Biotechnology, 35(11):1026–1028, 2017. doi: 10.1038/nbt.3988.

The CATH team. [dataset] Gene3D v21.0.1 profile HMM library (CATH v4.3.0). CATH database, https://download.cathdb.info/gene3d/CURRENT_RELEASE/, 2020.

The CATH team. [dataset] CATH v4.4.0. CATH database, https://download.cathdb.info/cath/releases/all-releases/v4_4_0/, 2025.

A. van den Oord, Y. Li, and O. Vinyals. Representation learning with contrastive predictive coding. 1807.03748, 2018. doi: 10.48550/arXiv.1807.03748.

M. van Kempen, S. S. Kim, C. Tumescheit, M. Mirdita, J. Lee, C. L. M. Gilchrist, J. Söding, and M. Steinegger. Fast and accurate protein structure search with Foldseek. Nature Biotechnology, 42(2):243–246, 2024. doi: 10.1038/s41587-023-01773-0.

M. Varadi, D. Bertoni, P. Magana, U. Paramval, I. Pidruchna, M. Radhakrishnan, M. Tsenkov, S. Nair, M. Mirdita, J. Yeo, O. Kovalevskiy, K. Tunyasuvunakool, A. Laydon, A. Žídek, H. Tomlinson, D. Hariharan, J. Abrahamson, T. Green, J. Jumper, E. Birney, M. Steinegger, D. Hassabis, and S. Velankar. AlphaFold Protein Structure Database in 2024: providing structure coverage for over 214 million protein sequences. Nucleic Acids Research, 52(D1):D368–D375, 2024. doi: 10.1093/nar/gkad1011.

L. Wang, X. Zhang, Y. Wang, and Z. Xue. SSAlign: fast and sensitive protein structure search at scale. Bioinformatics, 42 (10):btag789, 2026. doi: 10.1093/bioinformatics/btag789.

J. Xu and Y. Zhang. How significant is a protein structure similarity with TM-score = 0.5? Bioinformatics, 26(7):889–895, 2010. doi: 10.1093/bioinformatics/btq066.

Y. Yang, J. Zhan, H. Zhao, and Y. Zhou. A new size-independent score for pairwise protein structure alignment and its application to structure classification and nucleic-acid binding prediction. Proteins: Structure, Function, and Bioinformatics, 80(8):2080–2088, 2012. doi: 10.1002/prot.24100.

Y. Zhang and J. Skolnick. Scoring function for automated assessment of protein structure template quality. Proteins: Structure, Function, and Bioinformatics, 57(4):702–710, 2004. doi: 10.1002/prot.20264.

Y. Zhang and J. Skolnick. TM-align: a protein structure alignment algorithm based on the TM-score. Nucleic Acids Research, 33(7):2302–2309, 2005. doi: 10.1093/nar/gki524.

