## Supplemental material for "SG-Seek: Sensitive and Efficient Protein Structure Search through a Superposition Graph"

Supplementary material

#### S1. Method details and training data

##### S1.1. Encoder architecture and training

**Encoder architecture.** The encoder reads C$\alpha$ coordinates only. Each residue is described by the virtual bond and dihedral angles within $\pm 2$ residues and by its 16 nearest C$\alpha$ neighbours at least three positions apart in sequence, with their distances, directions, sequence separations and relative orientations. Two layers of width 96 pool over these neighbours and produce the residue representations that the two heads share. The encoder has 382,786 parameters: 210,722 in the shared layers, 17,179 in the letter head and 154,885 in the embedding head.

**Alphabets.** The letter head assigns each residue one letter in each of two alphabets of 76 letters. In a sweep of alphabet sizes on held-out pairs, the collision entropy of a single alphabet saturated near 7 bits per residue however many letters it had, whereas a pair of alphabets kept gaining entropy with size and reached about 9 bits at $76 \times 76$.

**Training pairs.** The training pairs come from an exhaustive search of 1,000 pool structures, drawn at random, against the rest of the pool. A superposition on the GPU screened every pair, and TM-align scored the pairs that passed the screen, which yielded 16.2 million pairs with $\mathrm{TM}_{\min} \geq 0.3$. For each query, the 32 structures that the screen ranked highest among those below this threshold serve as hard negatives in training.

**Letter head.** The letter head is trained on residue pairs $(i, j)$ that TM-align aligns in the training pairs, each weighted by its pair's TM-score, $\omega_{ij}$, normalised over the batch. Its loss has three terms:

$$\mathcal{L}_{\mathrm{letter}} = \mathcal{L}_{k\text{-mer}} + \lambda_{\mathrm{bal}} \, \mathcal{L}_{\mathrm{bal}} + \lambda_{\mathrm{res}} \, \mathcal{L}_{\mathrm{res}}, \qquad \lambda_{\mathrm{bal}} = 0.1, \; \lambda_{\mathrm{res}} = 1. \tag{S1}$$

With $p_i^{(f)}$ the letter distribution of residue $i$ in alphabet $f$, the probability that the $k$-mers starting at $i$ and $j$ consist of identical letters is $\pi(i, j) = \prod_{m=0}^{k-1} \prod_{f=1}^{2} \langle p_{i+m}^{(f)}, p_{j+m}^{(f)} \rangle$, with $k = 2$, and

$$\mathcal{L}_{k\text{-mer}} = -\frac{1}{k} \Big[ \sum_{(i,j)} \omega_{ij} \log \pi(i, j) - \log \bar{\pi}_{\mathrm{bg}} \Big] \tag{S2}$$

rewards aligned $k$-mers that consist of identical letters, relative to the mean $\bar{\pi}_{\mathrm{bg}}$ over random $k$-mer pairs of the batch. The balance term $\mathcal{L}_{\mathrm{bal}} = \frac{1}{2} \sum_f \big(1 - H(\bar{p}^{(f)}) / \log 76\big)$, with $H$ the entropy, keeps the batch's letter usage $\bar{p}^{(f)}$ spread over each alphabet. Because $\mathcal{L}_{k\text{-mer}}$ rewards only exact matches of consecutive letters, the residue term gives every aligned residue a graded signal, scoring its partner $j_i$ above the other residues of the batch:

$$\mathcal{L}_{\mathrm{res}} = \sum_i \omega_{ij_i} \Big[ \mathrm{softplus}(-z_{ij_i}) + \frac{1}{|N_i|} \sum_{n \in N_i} \mathrm{softplus}(z_{in}) \Big], \qquad z_{in} = e^s \langle v_i, v_n \rangle + b, \tag{S3}$$

where each letter has a learned unit-length vector, $v_i$ concatenates the vectors of residue $i$'s two letters, $N_i$ are the other residues of the batch, including those of hard negatives, and $s$ and $b$ are learned.

**Embedding head.** The embedding head pools residue representations through four-head attention into a 128-dimensional unit vector. With the shared layers fixed, it is trained on pairs of aligned regions $(a_i, b_i)$ from the training pairs with $\mathrm{TM}_{\min} \geq 0.4$ and from the homologue pairs below; $a_i$ is a whole chain or one of its segments (Section S1.4), and $b_i$ is the region of the partner aligned to it:

$$\mathcal{L}_{\mathrm{emb}} = \frac{1}{2} \sum_i w_i \Big[ -\log \frac{e^{\tau \langle a_i, b_i \rangle}}{\sum_{c \in K_i} e^{\tau \langle a_i, c \rangle}} - \log \frac{e^{\tau \langle a_i, b_i \rangle}}{\sum_j e^{\tau \langle a_j, b_i \rangle}} \Big], \tag{S4}$$

where $w_i$ is pair $i$'s TM-score normalised over the batch, $K_i$ holds the embeddings $b_j$ of the batch and those of hard negatives, except those of other known partners of $a_i$, and $\tau$ is a learned scale capped at 100.

**Substitution matrices.** The coarse alignment's substitution matrices are estimated from TM-align alignments of 10,575 homologue pairs of the training pool, found by sequence similarity (BLOSUM62 (Henikoff and Henikoff, 1992), $E < 10^{-3}$), and its gap penalties are chosen by a grid search on the same pairs.

#### S1.2. Training data

The training pool consists of 302,912 AFDB50 structures (Barrio-Hernandez et al., 2023) that pass two exclusion rules. First, each AFDB50 structure was searched with Foldseek's default parameters (`-e 10 --max-seqs 1000`) against the queries of SCOP140, CATH, PDB20 and AFDB590k (the TED-G3D queries are the CATH queries) and against the targets of SCOP140, CATH, PDB20 and HOMSTRAD, and excluded if any match had $E \leq 10^{-3}$ or a Foldseek-reported TM-score $\geq 0.5$ normalised by either length. Second, structures sharing the UniProt accession of a TED-G3D 1M or 5M target or of an AFDB590k target were excluded; AFDB590k's targets are the AFDB Swiss-Prot entries.

#### S1.3. Overlap between training data and evaluation sets

Table S1 counts the evaluation structures contained in the training data of each learned method, with one rule for all methods. A structure counts under either of two conditions: it shares an identifier with a training entry, or it has at least 95% global sequence identity to a training sequence. Identifiers are SCOPe sids, CATH domains and UniProt accessions; AFDB entries and TED-G3D domains are matched by the accession of their AFDB entry. Identity is the number of exact matches divided by the alignment columns of an Edlib (Šošić and Šikić, 2017) global alignment. The training data are SG-Seek's pool, SCOP40 (Reseek's copy, 11,206 domains), PLMSearch's SS-predictor training set (8,953 SCOPe and 21,474 CATH domains) and the 414,024 UniProt accessions of TM-Vec's training pairs, with their current UniProt sequences.

SG-Seek's pool contains none of the queries and none of the SCOP140, CATH, PDB20 and HOMSTRAD targets, against which it was filtered by structure. The pool contains no protein with the UniProt accession of an AFDB590k or TED-G3D target, but it still contains structures of other accessions that are at least 95% identical in sequence to 149 AFDB590k, 46 TED-G3D 1M and 57 TED-G3D 5M targets.

We did not restrict SCOP140 or CATH to queries outside the baselines' training data, because the restricted query sets would be small and would differ between methods. Foldseek's alphabet was trained on SCOPe40 (van Kempen et al., 2024), from which SCOP140 is also drawn, but its training list is not available, so Table S1 does not count Foldseek; Reseek's available training input shares a domain or a superfamily with at least 139 of the 140 SCOP140 queries, and PLMSearch's training set contains 344 of the 550 CATH queries. TED-G3D avoids this overlap because it evaluates on AFDB targets. Apart from TM-Vec's, no method's training data contain more than 0.7% of the TED-G3D 1M targets. TM-Vec's training pairs, SWISS-MODEL models of whole proteins, include the proteins of 75% of these targets, which are domains of AFDB Swiss-Prot chains. TM-Vec thus saw most of these proteins in training, though not as the evaluated domains, and its TED-G3D results may benefit from this overlap.

**Table S1.** Evaluation structures in each method's training data: structures that share an identifier with a training entry or have at least 95% global sequence identity to a training sequence. The CATH queries are also the TED-G3D queries.

| Evaluation set | Structures | SG-Seek | Reseek | PLMSearch | TM-Vec |
| --- | ---: | ---: | ---: | ---: | ---: |
| *Queries* | | | | | |
| SCOP140 | 140 | 0 | 100 | 79 | 34 |
| CATH | 550 | 0 | 113 | 344 | 40 |
| PDB20 | 186 | 0 | 0 | 0 | 12 |
| AFDB590k | 200 | 0 | 0 | 0 | 0 |
| *Targets* | | | | | |
| SCOP140 | 15,211 | 0 | 5,362 | 6,232 | 3,781 |
| CATH | 34,103 | 0 | 4,673 | 20,455 | 1,509 |
| PDB20 | 18,793 | 0 | 1,378 | 4,297 | 1,042 |
| AFDB590k | 590,183 | 149 | 5,394 | 5,072 | 422,266 |
| HOMSTRAD | 2,120 | 0 | 799 | 829 | 619 |
| TED-G3D 1M | 1,007,630 | 46 | 4,531 | 7,162 | 759,355 |
| TED-G3D 5M | 5,000,000 | 57 | 4,667 | 7,416 | 759,459 |

#### S1.4. Index and search parameters

**Index hyperparameters.** Construction adds $N_{\mathrm{b}} = 20{,}000$ structures per batch and superposes each new structure onto $N_{\mathrm{c}} = 10$ candidate representatives, chosen among the $N_{\mathrm{k}} = 100$ representatives ranked highest by $k$-mer matches. $N_{\mathrm{c}} = 10$ keeps construction at about ten superpositions per structure, and accuracy did not change significantly when $N_{\mathrm{k}}$ was raised to 1000 (Section S4.4). All experiments use these values except Section S4.4, which varies $N_{\mathrm{c}}$ and shows how much accuracy a larger $N_{\mathrm{c}}$ adds at proportionally higher construction cost. A structure joins a cluster at $\mathrm{TM}_{\min} \geq 0.5$, and two representatives are connected by an edge at $\mathrm{TM}_{\min} \geq 0.3$; both thresholds follow TM-score statistics (Section 2.3 of the main text).

**Search hyperparameters.** A search enters the graph at $B$ entry representatives, 1000 in SG-Seek's standard setting and 250 to 4000 along its search curves (Table S3); $B = 1000$ equals the number of prefilter candidates that Foldseek's default search passes to alignment (`--max-seqs 1000`). The graph walk then aligns up to $N_{\mathrm{w}} = 1000$ neighbours, equal to the standard $B$.

**Nominated members.** For homology retrieval, the GPU aligner superposes $Q$ onto the sub-representatives of nominated clusters, and the remaining members inherit those alignments and scores, so near-identical members are not aligned again. Geometric retrieval ranks hits by each target's own $\mathrm{TM}_q$, which an inherited score would only approximate; the GPU aligner therefore superposes $Q$ onto every nominated member.

**AA bypass hyperparameters.** The AA bypass aligns the top $N_{\mathrm{AA}} = 2000$ candidates of its gapless scan by Smith–Waterman with gap-open and gap-extension penalties of 11 and 1. $N_{\mathrm{AA}}$ equals the $B + N_{\mathrm{w}}$ structural alignments of the standard setting, so that sequence and structure supply equally many candidates.

**GPU alignment.** The refinement runs six weighted least-squares superposition steps from each of three starts, the coarse alignment and its first and second halves. Each aligned residue pair is weighted by $(1 + d^2/d_0^2)^{-2}$, where $d$ is its distance after superposition and $d_0$ the TM-score's length-dependent scale, so that no step lowers the TM-score.

**Index construction.** Structures are added from the longest to the shortest. The candidate representatives of a new structure are ranked by their number of $k$-mer matches on a common diagonal, as in the prefilter of MMseqs2 (Steinegger and Söding, 2017); among the $N_{\mathrm{k}}$ highest-ranked, the GPU aligner superposes the structure onto the first $N_{\mathrm{c}}$ that are at most twice its length. Within a cluster, a member joins the sub-cluster of its representative, or of the best of up to ten sub-representatives, at $\mathrm{TM}_{\min} \geq 0.8$, and otherwise starts a new sub-cluster. Segments are contiguous pieces of at least 40 residues, cut recursively from a chain by normalised cuts (Shi and Malik, 2000) of its C$\alpha$ contact map; the whole chain and every segment are indexed.

**Ranking.** The extreme-value distribution of Eq. 3 of the main text is $\Pr(\mathrm{TM} \geq x) = 1 - \exp\left(-e^{-(x-\mu)/\sigma}\right)$, with $\mu = 0.1512$ and $\sigma = 0.0242$ (Xu and Zhang, 2010). The $E$-value of an AA alignment is computed from its score as in MMseqs2 (Steinegger and Söding, 2017), with the total number of residues in the database as the search space. Because $x_t$ is region-normalised and may be borrowed from a neighbour, it is not the TM-score of a single superposition, and $S_t$ is a ranking score rather than a calibrated significance.

### S2. TED-G3D characterisation

**Domains.** TED (Lau et al., 2024) divides AFDB chains into domains by the consensus of three domain parsers, Chainsaw, Merizo and UniDoc; we used its high- and medium-consensus domains, whose boundaries at least two of the three parsers agree on. A domain may consist of several segments of its chain, for example when another domain is inserted into it; we joined such segments into one domain. TED's boundaries refer to AFDB v4, and the sequences of a few chains differ in AFDB v6, which we used. Of the 1,009,858 domains, we therefore excluded 2,008 whose sequence no longer matched its TED record and 220 whose boundaries no longer fit the chain, keeping 1,007,630. The 5M set adds TED domains of AFDB50 chains that are not in the 1M set, cut by the same rules. Whole chains were added, with all their domains, in the SHA-256 order of their chain identifiers, an arbitrary but reproducible order, until the set reached 5,000,000 domains.

**Labels.** We assigned CATH superfamilies with the Gene3D workflow (Lewis et al., 2018), using the Gene3D v21.0.1 profile-HMM library (based on CATH v4.3.0), HMMER 3.4 (Eddy, 2011) and cath-resolve-hits (Lewis et al., 2019). HMMER's hmmsearch compared each domain with the Gene3D profile HMMs and kept hits with a domain $E$-value $\leq 10^{-3}$; cath-resolve-hits chose a non-overlapping set of these hits, discarding hits below 25 bits; Gene3D's assignment script mapped the resolved hits to superfamilies; and a domain was labelled with the superfamily of the resolved hit that overlapped it most, when that hit covered at least 80% of the domain. Of these domains, 712,857 targets in the 1M set and 2,155,033 targets in the 5M set received labels. On a sample of 7,684 domains, Gene3D agreed with TED's own Foldseek-derived superfamily assignment for 95%.

The 1M set spans 4,296 superfamilies and 1,209 topologies, and the 5M set 5,361 superfamilies and 1,336 topologies. The median query has approximately 190 superfamily and 2,600 topology positives.

### S3. Evaluation protocols

#### S3.1. Homology and geometric retrieval

Table S2 lists the datasets, their sizes and the levels at which homology retrieval is scored. SCOP140 follows Dali's fold-detection benchmark (Holm, 2019), with SCOPe 2.07 labels (Chandonia et al., 2019). CATH uses v4.4 S40 domains (Sillitoe et al., 2021) and 550 queries, one per superfamily, with at least one positive at each evaluated level. TED-G3D (Section S2) searches the same 550 queries against its 1M or 5M domains and is scored at the topology and superfamily levels. Its queries carry CATH v4.4 codes and its targets Gene3D assignments based on CATH v4.3; both releases use the same C.A.T.H hierarchy of class, architecture, topology and homologous superfamily, so we compare their codes as they are. Levels are exclusive on all three benchmarks. A positive counts only at the most specific level it shares with the query (SCOP140: family, superfamily, fold; CATH: S35 sequence cluster, homologous superfamily (H), topology (T); TED-G3D: H, T).

For each query, we compute the F1-score of every prefix of its ranked hit list, and $F_{\max}$ is the highest of these. The F1-score of a prefix is $2\,\mathrm{TP}/(n + P)$, where TP is the number of true positives in the prefix, $n$ the number of hits in the prefix and $P$ the number of positives in the database at the evaluated level. Positives at other levels are ignored; hits from different folds or topologies are false positives. A TED-G3D query whose topology contains no other labelled superfamily has no topology positives and is averaged at the superfamily level only. Foldseek, Reseek (Edgar, 2024) and Dali rank hits by $E$-value, P-value and Z-score, respectively; SSAlign ranks by reported similarity, PLMSearch (Liu et al., 2024) by predicted TM-score and TM-Vec (Hamamsy et al., 2024) by cosine similarity. GTalign (Margelevičius, 2024) and TM-align (Zhang and Skolnick, 2005) rank hits by $\mathrm{TM}_{\mathrm{avg}}$ for homology retrieval and by $\mathrm{TM}_q$ for geometric retrieval.

AFDB590k searches 200 AFDB50 (Varadi et al., 2024) queries outside the target set. TM-align rescores each method's top 1000 hits using the residue correspondences that the method reports. P@10 is the fraction of a query's first ten hits, in the method's own order, with $\mathrm{TM}_q \geq 0.5$, averaged over queries; it needs no list of each query's true matches. PDB20's targets are the 18,793 protein chains among the 18,801 entries of GTalign's list. On PDB20, we follow GTalign's evaluation. For each query, TM-align rescores a method's first 4000 hits, computing $\mathrm{TM}_q$ from the residue correspondences the method reports rather than realigning them. The hits of all 186 queries are then pooled into one list in the order of the method's own scores, and the metric is the sum of $\mathrm{TM}_q$ over the first 30,000 hits of this list. A method thus scores high if it ranks the structurally most similar targets first and aligns them well. Geometric retrieval scores the residue correspondences each method reports, so SSAlign and PLMSearch, which report none, are not evaluated.

**Table S2.** Datasets for homology and geometric retrieval. Levels: classification levels at which homology retrieval is scored; –: not applicable.

| Task | Dataset | Queries | Targets | Levels |
| --- | --- | ---: | ---: | --- |
| Homology | SCOP140 | 140 | 15,211 | fold, superfamily, family |
| | CATH | 550 | 34,103 | topology, superfamily, S35 |
| | TED-G3D 1M | 550 | 1,007,630 | topology, superfamily |
| | TED-G3D 5M | 550 | 5,000,000 | topology, superfamily |
| Geometry | AFDB590k | 200 | 590,183 | – |
| | PDB20 | 186 | 18,793 | – |

#### S3.2. Software and execution settings

Table S3 lists the version and settings of every method. For geometric retrieval, TM-Vec's hits were aligned with the authors' DeepBLAST (Hamamsy et al., 2024), which accepts targets of up to 2047 residues; hits to longer targets (9 of 18,600 on PDB20 and 19 of 20,000 on AFDB590k) scored zero. Query encoding is included in each TM-Vec search time; target encoding is index construction. On TED-G3D 5M, PLMSearch's similarity step ran on the CPU, as its GPU implementation holds all target embeddings in GPU memory, more than the V100's 32 GB. Reseek offers three statistical models (family, superfamily and fold), each of which sets both the alignment weights and the P-values. We ran each at Reseek's standard setting on SCOP140, CATH and PDB20 and chose the fold-level model, which gave the highest $F_{\mathrm{max}}$ at most levels of SCOP140 and CATH and the highest summed $\mathrm{TM}_q$ on PDB20; choosing on the test sets favours Reseek. Reseek converted the query structures to its input format on one thread because its multithreaded conversion crashed intermittently. Dali's hierarchical search also reports each query's alignment with itself, which we removed before evaluation. All benchmarks ran on a single node with two Intel Xeon Gold 5218 CPUs (2.3 GHz, 16 cores each, 64 hardware threads in total), 512 GB of DDR4 memory and two Tesla V100-SXM2-32GB GPUs; every run had access to all 64 threads. Where a setting had to be chosen, we chose in favour of the baselines. GTalign and TM-align rank by $\mathrm{TM}_{\mathrm{avg}}$, the ordering Foldseek's benchmark found best for TM-align, and Foldseek's maximum number of prefilter hits passed to alignment (`--max-seqs`) was varied up to 64,000. Timed runs did not overlap. A search that exceeded 8 h is reported as out of time (OOT); index construction was timed separately and did not count toward this limit.

#### S3.3. Paired comparisons

Differences use percentile 95% confidence intervals from 10,000 paired query bootstrap resamples with seed 0. Intervals are computed per comparison, without adjustment for multiple comparisons; an interval excluding zero corresponds to a two-sided test at the 5% level.

### S4. Homology retrieval and index construction

#### S4.1. Retrieval at the standard settings

Table S4 lists the homology retrieval of every method at its standard setting, the filled markers of Fig. 2 of the main text, and adds Dali's hierarchical search, which Fig. 2 does not plot.

**Table S3.** Versions and settings of the evaluated methods. The last column gives the setting varied along each method's search curves, with the standard setting in parentheses. Foldseek's standard setting is the one its two papers benchmark (van Kempen et al., 2024; Kallenborn et al., 2025).

| Method | Version | Settings | Search curve (standard) |
|---|---|---|---|
| SG-Seek | this work | Section S1.4 | $B$: 250–4000 (1000) |
| Foldseek | GPU, commit `e28c8d2` | `--gpu 1 --prefilter-mode 1 -s 9.5 -e 10` | `--max-seqs`: 500–64,000 (2000) |
| Foldseek cluster | as Foldseek | as Foldseek, with `--cluster-search 1` on clusters from `foldseek cluster -c 0.9` | as Foldseek |
| Reseek | v3.01, commit `0fb5c70` | `-stats fold -pvalue 1` | mode: fast, sensitive, very sensitive (sensitive) |
| SSAlign | commit `5fe2fb92` | SaProt (Su et al., 2024) 650M embeddings, 512-dimensional whitening, cosine cutoff 0.3; output depth the larger of the prefilter size and 1000 | prefilter size: 500–8000 (2000) |
| PLMSearch | commit `d6df1dc` | the authors' SS-predictor, ESM-1b (Rives et al., 2021) weights and Pfam (Mistry et al., 2021) database | – (authors' settings) |
| TM-Vec | commit `49df71a` | `tm_vec_swiss_model_large`; ProtT5-XL-UniRef50 (Elnaggar et al., 2022) embeddings of full-length sequences; DeepBLAST commit `ec661fa`, `deepblast-v3` weights | returned hits: 100, 1000, 10,000 (1000); 10,000 for homology retrieval only |
| GTalign | v1.0.1 | `-s 0.44 --nhits 50000 --nalns 50000 --add-search-by-ss` | speed/pre-score: 9/0.3, 9/0.4, 13/0.3, 13/0.4 (9/0.3, the authors' evaluation settings) |
| TM-align | US-align (Zhang et al., 2022), commit `c2ea1ce7` | TM-align mode, all pairs | – |
| Dali | DaliLite v5 | all pairs; hierarchical search on clusters at 70% sequence identity | – |

**Table S4.** Homology retrieval of every method at its standard setting: mean per-query $F_{\max}$ and end-to-end search time of all queries (s). Bold: highest $F_{\max}$ in each column; underlined: second highest; *: the 95% paired bootstrap interval of the difference from the second highest excludes zero (Section S3.3). T: topology; SF: superfamily; F: family; OOT: the search exceeded 8 h.

| | SCOP140 | | | | CATH | | | | TED-G3D 1M | | | TED-G3D 5M | | |
|---|---|---|---|---|---|---|---|---|---|---|---|---|---|---|
| Method | fold | SF | F | s | T | SF | S35 | s | T | SF | s | T | SF | s |
| SG-Seek | **0.384** | 0.794 | **0.969** | 17.5 | **0.530**$^*$ | **0.912**$^*$ | **0.992** | 66.1 | **0.335**$^*$ | **0.806**$^*$ | 125 | **0.192** | **0.714**$^*$ | 327 |
| Foldseek | 0.212 | 0.602 | 0.944 | 3.9 | 0.274 | 0.823 | 0.984 | 6.9 | 0.066 | 0.647 | 24.1 | 0.023 | 0.514 | 75.7 |
| Foldseek cluster | 0.228 | 0.627 | 0.927 | 6.3 | 0.317 | 0.833 | $\underline{0.988}$ | 11.5 | 0.161 | 0.718 | 52.5 | 0.061 | 0.563 | 60.7 |
| Reseek | 0.187 | 0.594 | 0.920 | 7.3 | 0.197 | 0.797 | 0.977 | 17.7 | 0.047 | 0.630 | 119 | 0.017 | 0.503 | 422 |
| SSAlign | 0.198 | 0.474 | 0.769 | 95.9 | 0.251 | 0.807 | 0.974 | 303 | 0.093 | 0.701 | 318 | 0.047 | 0.586 | 422 |
| PLMSearch | 0.231 | 0.786 | 0.897 | 36.1 | 0.254 | 0.802 | 0.904 | 71.8 | $\underline{0.210}$ | $\underline{0.749}$ | 962 | $\underline{0.181}$ | $\underline{0.672}$ | 5,334 |
| TM-Vec | 0.108 | 0.423 | 0.713 | 19.1 | 0.213 | 0.702 | 0.913 | 42.3 | 0.061 | 0.617 | 79.7 | 0.026 | 0.491 | 138 |
| GTalign | 0.318 | 0.654 | 0.891 | 203 | 0.474 | 0.896 | 0.983 | 1,166 | OOT | | | OOT | | |
| TM-align | 0.348 | 0.676 | 0.902 | 4,814 | $\underline{0.503}$ | $\underline{0.897}$ | 0.983 | 19,763 | OOT | | | OOT | | |
| Dali | $\underline{0.360}$ | **0.800** | $\underline{0.951}$ | 13,699 | OOT | | | | OOT | | | OOT | | |
| Dali hierarchical | $\underline{0.360}$ | $\underline{0.798}$ | $\underline{0.951}$ | 13,807 | OOT | | | | OOT | | | OOT | | |

#### S4.2. Sensitivity up to the first false positive

Foldseek's SCOPe benchmark evaluates homology search by each query's sensitivity up to the first false positive. For each query and level, it is the fraction of that level's positives ranked above the first hit from a different fold or topology, computed from the same ranked lists and level definitions as $F_{\max}$ (Table S5). SG-Seek's sensitivity exceeded Foldseek's at every level, by 0.009 to 0.195, and no method's was significantly higher than SG-Seek's at any level (Section S3.3). Other methods were higher only at a few levels: Dali and its hierarchical search at the SCOP140 fold and superfamily levels, PLMSearch at the SCOP140 superfamily level, and GTalign and TM-align at the CATH topology level, by at most 0.002.

**Table S5.** Sensitivity up to the first false positive at the standard settings, mean over queries, and end-to-end search time of all queries (s), from the searches of Table S4. Bold: highest in each column; underlined: second highest. No column's highest value differs significantly from the second highest (Section S3.3). SF: superfamily; F: family; T: topology; OOT: the search exceeded 8 h.

| | SCOP140 | | | | CATH | | | |
|---|---|---|---|---|---|---|---|---|
| Method | fold | SF | F | s | T | SF | S35 | s |
| SG-Seek | <u>0.186</u> | 0.671 | **0.953** | 17.5 | 0.157 | **0.807** | **0.984** | 66.1 |
| Foldseek | 0.081 | 0.476 | 0.914 | 3.9 | 0.075 | 0.700 | 0.975 | 6.9 |
| Foldseek cluster | 0.093 | 0.497 | 0.898 | 6.3 | 0.081 | 0.713 | <u>0.980</u> | 11.5 |
| Reseek | 0.084 | 0.472 | 0.881 | 7.3 | 0.075 | 0.698 | 0.973 | 17.7 |
| SSAlign | 0.072 | 0.308 | 0.704 | 95.9 | 0.069 | 0.672 | 0.967 | 303 |
| PLMSearch | 0.150 | **0.731** | 0.859 | 36.1 | 0.100 | 0.669 | 0.878 | 71.8 |
| TM-Vec | 0.031 | 0.266 | 0.640 | 19.1 | 0.049 | 0.544 | 0.896 | 42.3 |
| GTalign | 0.165 | 0.528 | 0.831 | 203 | <u>0.158</u> | <u>0.803</u> | <u>0.980</u> | 1,166 |
| TM-align | 0.170 | 0.557 | 0.852 | 4,814 | **0.159** | <u>0.803</u> | <u>0.980</u> | 19,763 |
| Dali | **0.190** | <u>0.711</u> | <u>0.933</u> | 13,699 | OOT | | | |
| Dali hierarchical | **0.190** | 0.709 | <u>0.933</u> | 13,807 | OOT | | | |

#### S4.3. Index construction

Index construction was timed on the benchmark node, separately from the searches (Table S6). SSAlign, PLMSearch and TM-Vec embed every target with a protein language model (SaProt, ESM-1b and ProtT5, respectively), and PLMSearch also scans every target against Pfam. Their construction was projected to exceed 8 h on TED-G3D, and TM-Vec's also on AFDB590k; projected from 2% of the targets, SSAlign and PLMSearch needed 12–13 h on TED-G3D 1M and 59–66 h on TED-G3D 5M. These indexes were therefore built without the time limit, and only their searches were timed.

**Table S6.** Index construction wall time (s) and index size (GiB) of the database-search methods; the exhaustive aligners build no search index. Sizes count each index's own files. SG-Seek's index is built from the dataset's Foldseek database, and its time and size cover that database, the superposition graph, the segment-embedding index and the AA index. Foldseek cluster: Foldseek's database and its clustering. >8 h: construction projected from 2% of the targets to exceed 8 h; these indexes were built without the time limit. n/a: not evaluated on this database.

| | SCOP140 | | CATH | | TED-G3D 1M | | TED-G3D 5M | | PDB20 | | AFDB590k | |
|---|---|---|---|---|---|---|---|---|---|---|---|---|
| Method | s | GiB | s | GiB | s | GiB | s | GiB | s | GiB | s | GiB |
| SG-Seek | 25.2 | 0.058 | 32.5 | 0.095 | 463 | 2.43 | 2,550 | 12.01 | 32.7 | 0.087 | 740 | 3.14 |
| Foldseek | 1.6 | 0.035 | 2.6 | 0.052 | 51.9 | 1.56 | 245 | 7.07 | 2.4 | 0.043 | 78.7 | 1.82 |
| Foldseek cluster | 12.2 | 0.033 | 17.3 | 0.052 | 130 | 1.41 | 3,817 | 6.97 | 18.6 | 0.045 | 200 | 1.85 |
| Reseek | 0.6 | 0.027 | 0.8 | 0.039 | 15.5 | 1.07 | 610 | 4.55 | 0.8 | 0.033 | 19.8 | 1.63 |
| SSAlign | 917 | 0.126 | 1,690 | 0.231 | >8 h | 4.96 | >8 h | 27.24 | n/a | | n/a | |
| PLMSearch | 840 | 0.078 | 1,466 | 0.174 | >8 h | 5.17 | >8 h | 25.63 | n/a | | n/a | |
| TM-Vec | 1,184 | 0.029 | 1,897 | 0.065 | >8 h | 1.95 | >8 h | 9.68 | 1,565 | 0.036 | >8 h | 1.14 |

#### S4.4. Number of superpositions

To measure how construction cost and accuracy grow with $N_{\mathrm{c}}$, we built TED-G3D 1M indexes with $N_{\mathrm{c}} = 10$, 20, 50 and 100. So that each structure still had enough candidates at $N_{\mathrm{c}} = 100$, these indexes chose their candidates among $N_{\mathrm{k}} = 1000$ representatives of the $k$-mer ranking instead of 100. Table S7 lists their cost. Superpositions grew in proportion to $N_{\mathrm{c}}$. A larger $N_{\mathrm{c}}$ also leaves fewer and larger clusters, so a search at the same $B$ aligns more structures and takes longer.

Fig. S1 plots the accuracy of each index against $B$ and against search time. At the same $B$, topology-level $F_{\mathrm{max}}$ rose with $N_{\mathrm{c}}$, each increase adding less; from $N_{\mathrm{c}} = 10$ to 100, it rose by 0.057 to 0.073, whereas superfamily-level $F_{\mathrm{max}}$ rose by at most 0.004. The $N_{\mathrm{c}} = 10$ index matched the standard index, so the longer candidate list alone did not change accuracy. The gains cost search time, 1.8 to 1.9 times the standard index's at $N_{\mathrm{c}} = 100$; against search time, the larger indexes still lie above the standard index's curve, but closer to it.

#### S4.5. Cost of each superposition

SG-Seek's refinement starts from the coarse alignment, whereas GTalign's searches a grid of alignment fragments (Section 2.2 of the main text). We built and searched the TED-G3D 1M index with each refinement, leaving everything else unchanged. Our refinement cut the construction superpositions from 271.3 to 182.9 s, the whole construction from 496.7 to 404.7 s and the search at $B = 1000$ from 163.9 to 125.2 s. At $B = 1000$, topology-level $F_{\mathrm{max}}$ was 0.335 with our refinement and 0.336 with GTalign's,

**Table S7.** Construction and search cost of the superposition graph on TED-G3D 1M. Standard: the index used in the main text ($N_{\mathrm{c}} = 10$, $N_{\mathrm{k}} = 100$). $N_{\mathrm{c}}$ rows: $N_{\mathrm{k}} = 1000$. Every representative, All pairs: each structure superposed onto every representative already in the index and at most twice its length, or all pairs of structures; these were counted, not built, and their times are extrapolated from the standard build's superposition rate. Construction time: wall time of the construction's superpositions. Search time: end-to-end, all queries.

| | Construction | | Search ($B = 1000$) | |
|---|---|---|---|---|
| Index | Superpositions per structure | s | Alignments per query | s |
| Standard | 9.9 | 182.9 | 5,745 | 125.2 |
| $N_{\mathrm{c}} = 10$ | 10.0 | 184.9 | 5,865 | 126.5 |
| $N_{\mathrm{c}} = 20$ | 20.0 | 307.7 | 6,798 | 150.5 |
| $N_{\mathrm{c}} = 50$ | 50.0 | 708.3 | 8,387 | 202.8 |
| $N_{\mathrm{c}} = 100$ | 99.9 | 1,341.8 | 9,641 | 237.0 |
| Every representative | 32,926 | 7.0 GPU-days | | |
| All pairs | 503,815 | 107.5 GPU-days | | |

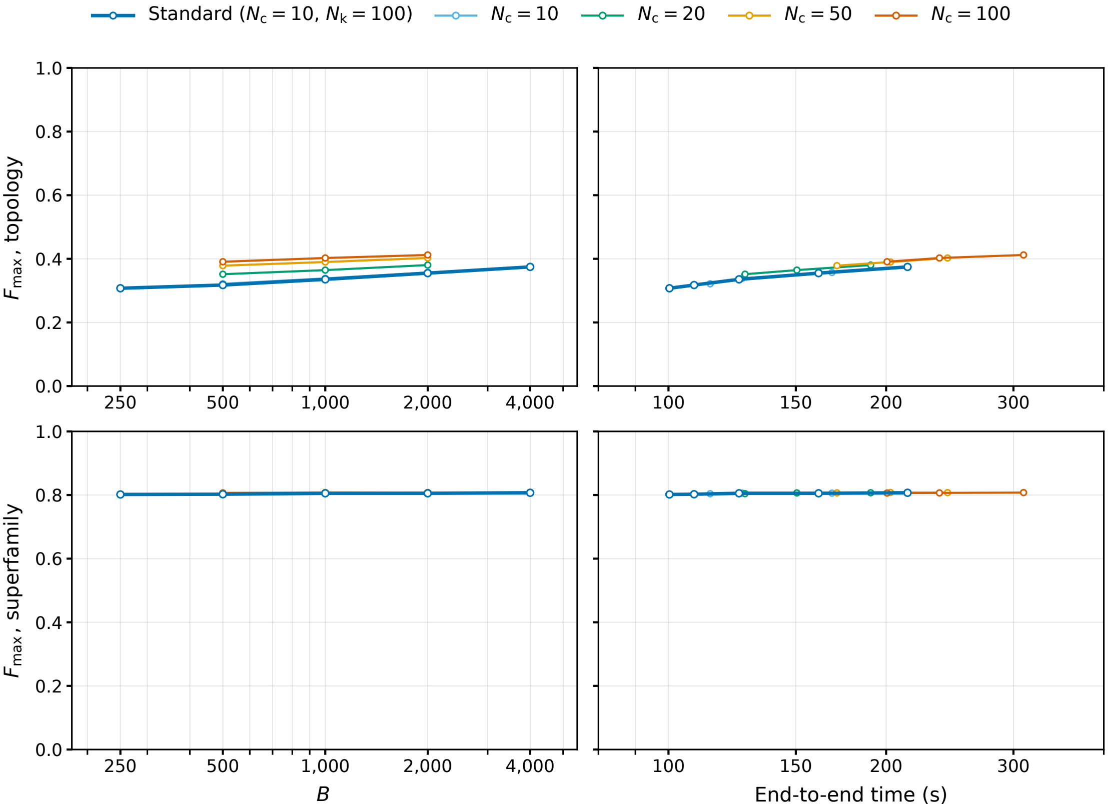


**Figure S1** Accuracy of the superposition graph on TED-G3D 1M as $N_{\mathrm{c}}$ grows: mean topology- and superfamily-level $F_{\mathrm{max}}$ of the standard index ($N_{\mathrm{c}} = 10$, $N_{\mathrm{k}} = 100$; $B = 250$ to 4000) and of the indexes built with $N_{\mathrm{c}} = 10$, 20, 50 and 100 ($N_{\mathrm{k}} = 1000$; $B = 500$, 1000 and 2000), against $B$ (left) and end-to-end search time (right). Every point is a measured search.

and superfamily-level $F_{\mathrm{max}}$ 0.806 and 0.805; neither difference was significant (paired 95% confidence interval including zero, Section S3.3).

### S5. Component ablations

Each variant replaces or removes one component of the full configuration, and all were run on SCOP140, TED-G3D 1M and AFDB590k (Table S8). The **singleton index** sets the cluster-joining threshold above 1, so every structure becomes a representative, and still joins representatives by edges at $\mathrm{TM}_{\mathrm{min}} \geq 0.3$. The variant with **no graph walk** keeps its clusters but no edges between representatives, so a search reaches only the clusters of its entry representatives. **Ranking by $\mathbf{TM_{avg}}$** orders the same alignments by $\mathrm{TM}_{\mathrm{avg}}$ instead of by Eqs. 1–2 of the main text. **3Di letters**, from Foldseek's structural alphabet (van Kempen et al., 2024), replace the learned letters in index construction and search. With **entry representatives by letters**, a GPU scan of the representatives' learned letters replaces embedding search; each representative is scored by its best gapless local alignment with a profile of the query, which holds at each position the substitution score of the query's letter against every letter, summed over the two alphabets, and the top $B$ are kept. **Progres embeddings** replace SG-Seek's segment embeddings in choosing the entry representatives. The variant with **no AA bypass** turns off the bypass of Section 2.5 of the main text.

Both levels of the superposition graph contributed on TED-G3D 1M. Without the cluster level, topology-level $F_{\max}$ fell from 0.335 to 0.169, and without the graph walk to 0.241; both variants were also lower at the superfamily level and in P@10 on AFDB590k. On SCOP140, with 15,211 targets, the singleton index was as accurate as the full configuration. On this benchmark, the ranking of Eqs. 1–2 of the main text added 0.136 at the superfamily level over ranking by $\mathrm{TM}_{\mathrm{avg}}$, and the AA bypass added 0.027 at the family level, where close homologues are detectable by sequence. Table S8 gives the effects of the other components.

**Table S8.** Retrieval of the full configuration and of each variant. SCOP140 and TED-G3D 1M: mean $F_{\max}$; AFDB590k: P@10. SF: superfamily. *: lower than the full configuration, paired 95% confidence interval excluding zero (Section S3.3). –: not applicable (geometric retrieval ranks by $\mathrm{TM}_q$).

| | SCOP140 | | | TED-G3D 1M | | AFDB590k |
|---|---|---|---|---|---|---|
| Configuration | fold | SF | family | topology | SF | P@10 |
| Full configuration | 0.384 | 0.794 | 0.969 | 0.335 | 0.806 | 0.606 |
| Singleton index (no cluster level) | 0.384 | 0.816 | 0.979 | 0.169* | 0.775* | 0.592* |
| No graph walk | 0.365 | 0.771* | 0.966 | 0.241* | 0.758* | 0.592* |
| Ranking by $\mathrm{TM}_{\mathrm{avg}}$ (not Eqs. 1–2) | 0.333* | 0.658* | 0.915* | 0.328* | 0.804 | – |
| 3Di letters (not learned letters) | 0.397 | 0.814 | 0.977 | 0.315* | 0.804 | 0.600 |
| Entry representatives by letters (not embeddings) | 0.379 | 0.802 | 0.983 | 0.330* | 0.805 | 0.604 |
| Progres embeddings (not SG-Seek's) | 0.399 | 0.794 | 0.983 | 0.331 | 0.807 | 0.597 |
| No AA bypass | 0.384 | 0.797 | 0.943* | 0.336 | 0.801 | 0.582* |

### S6. Alignment quality

We measured alignment quality on HOMSTRAD (Mizuguchi et al., 1998) as distributed with the GTalign evaluation, with 398 families, 2,120 structures and curated reference alignments. Each family's first member was searched against all 2,120 structures with every structure a candidate (SG-Seek $B = 4000$; Foldseek with `--exhaustive-search 1`; GTalign at speed 9 without prefiltering; Reseek's most sensitive mode (very sensitive)).

We scored each method's alignments in two ways (Table S9). The first compares an alignment with the reference alignment of the same pair, as in van Kempen et al. (2024): sensitivity is the fraction of the reference's aligned residue pairs that the alignment also contains, and precision is the fraction of the alignment's residue pairs that the reference also contains. It uses one pair per family, the first and last members, 398 pairs in all. The second scores an alignment by its TM-score, computed by TM-align (Zhang and Skolnick, 2005) on the alignment as returned, without realigning, and taken as the larger of the two scores normalised by either structure's length. As in Margelevičius (2024), it uses every pair of a family's first member with another member of its family, 1,722 pairs in all. A pair for which a method returned no alignment scores zero.

SG-Seek's alignments matched the reference as closely as those of GTalign and TM-align, with sensitivity 0.848 against 0.847 and 0.846 and precision 0.862 against 0.859 and 0.858, and scored 0.004 lower in mean TM-score; SG-Seek's search took 19 s, against 148 s for GTalign and 2,256 s for TM-align. Foldseek and Reseek searched faster, but their alignments were lower than SG-Seek's in sensitivity, precision and mean TM-score. SG-Seek, GTalign and TM-align, which maximise the TM-score, all exceeded the TM-score of the reference alignments themselves.

**Table S9.** Alignment quality on HOMSTRAD. Sens., Prec.: sensitivity and precision against the reference alignments on the 398 first–last pairs; TM: mean TM-score of the alignments (larger normalisation) on all 1,722 first-member pairs; TM $\geq 0.5$: pairs reaching it; Time: end-to-end search time of the 398 queries. Bold: highest among the methods in each column; underlined: second highest. Reseek returned no alignment for 45 pairs, which count as zero in every column.

| Method | Sens. | Prec. | TM | TM $\geq 0.5$ | Time (s) |
|---|---|---|---|---|---|
| SG-Seek | **0.848** | **0.862** | $\underline{0.805}$ | 1,658 | 19 |
| Foldseek | 0.793 | 0.822 | 0.753 | 1,556 | 5 |
| Reseek | 0.786 | 0.797 | 0.759 | 1,579 | 15 |
| GTalign | $\underline{0.847}$ | $\underline{0.859}$ | **0.809** | $\underline{1,668}$ | 148 |
| TM-align | 0.846 | 0.858 | **0.809** | **1,669** | 2,256 |
| Reference alignment | 1.000 | 1.000 | 0.790 | 1,640 | – |

### References



I. Barrio-Hernandez, J. Yeo, J. Jänes, M. Mirdita, C. L. M. Gilchrist, T. Wein, M. Varadi, S. Velankar, P. Beltrao, and M. Steinegger. Clustering predicted structures at the scale of the known protein universe. *Nature*, 622(7983):637–645, 2023. doi: 10.1038/s41586-023-06510-w.

J.-M. Chandonia, N. K. Fox, and S. E. Brenner. SCOPe: classification of large macromolecular structures in the structural classification of proteins—extended database. *Nucleic Acids Research*, 47(D1):D475–D481, 2019. doi: 10.1093/nar/gky1134.

S. R. Eddy. Accelerated profile HMM searches. *PLoS Computational Biology*, 7(10):e1002195, 2011. doi: 10.1371/journal.pcbi.1002195.

R. C. Edgar. Protein structure alignment by Reseek improves sensitivity to remote homologs. *Bioinformatics*, 40(11):btae687, 2024. doi: 10.1093/bioinformatics/btae687.

A. Elnaggar, M. Heinzinger, C. Dallago, G. Rehawi, Y. Wang, L. Jones, T. Gibbs, T. Feher, C. Angerer, M. Steinegger, D. Bhowmik, and B. Rost. ProtTrans: Toward understanding the language of life through self-supervised learning. *IEEE Transactions on Pattern Analysis and Machine Intelligence*, 44(10):7112–7127, 2022. doi: 10.1109/TPAMI.2021.3095381.

T. Hamamsy, J. T. Morton, R. Blackwell, D. Berenberg, N. Carriero, V. Gligorijevic, C. E. M. Strauss, J. K. Leman, K. Cho, and R. Bonneau. Protein remote homology detection and structural alignment using deep learning. *Nature Biotechnology*, 42(6):975–985, 2024. doi: 10.1038/s41587-023-01917-2.

S. Henikoff and J. G. Henikoff. Amino acid substitution matrices from protein blocks. *Proceedings of the National Academy of Sciences*, 89(22):10915–10919, 1992. doi: 10.1073/pnas.89.22.10915.

L. Holm. Benchmarking fold detection by DaliLite v.5. *Bioinformatics*, 35(24):5326–5327, 2019. doi: 10.1093/bioinformatics/btz536.

F. Kallenborn, A. Chacon, C. Hundt, H. Sirelkhatim, K. Didi, S. Cha, C. Dallago, M. Mirdita, B. Schmidt, and M. Steinegger. GPU-accelerated homology search with MMseqs2. *Nature Methods*, 22(10):2024–2027, 2025. doi: 10.1038/s41592-025-02819-8.

A. M. Lau, N. Bordin, S. M. Kandathil, I. Sillitoe, V. P. Waman, J. Wells, C. A. Orengo, and D. T. Jones. Exploring structural diversity across the protein universe with The Encyclopedia of Domains. *Science*, 386(6721):eadq4946, 2024. doi: 10.1126/science.adq4946.

T. E. Lewis, I. Sillitoe, N. Dawson, S. D. Lam, T. Clarke, D. Lee, C. Orengo, and J. Lees. Gene3D: extensive prediction of globular domains in proteins. *Nucleic Acids Research*, 46(D1):D435–D439, 2018. doi: 10.1093/nar/gkx1069.

T. E. Lewis, I. Sillitoe, and J. G. Lees. cath-resolve-hits: a new tool that resolves domain matches suspiciously quickly. *Bioinformatics*, 35(10):1766–1767, 2019. doi: 10.1093/bioinformatics/bty863.

W. Liu, Z. Wang, R. You, C. Xie, H. Wei, Y. Xiong, J. Yang, and S. Zhu. PLMSearch: protein language model powers accurate and fast sequence search for remote homology. *Nature Communications*, 15(1):2775, 2024. doi: 10.1038/s41467-024-46808-5.

M. Margelevičius. GTalign: spatial index-driven protein structure alignment, superposition, and search. *Nature Communications*, 15(1):7305, 2024. doi: 10.1038/s41467-024-51669-z.

J. Mistry, S. Chuguransky, L. Williams, M. Qureshi, G. A. Salazar, E. L. L. Sonnhammer, S. C. E. Tosatto, L. Paladin, S. Raj, L. J. Richardson, R. D. Finn, and A. Bateman. Pfam: The protein families database in 2021. *Nucleic Acids Research*, 49(D1):D412–D419, 2021. doi: 10.1093/nar/gkaa913.

K. Mizuguchi, C. M. Deane, T. L. Blundell, and J. P. Overington. HOMSTRAD: a database of protein structure alignments for homologous families. *Protein Science*, 7(11):2469–2471, 1998. doi: 10.1002/pro.5560071126.

A. Rives, J. Meier, T. Sercu, S. Goyal, Z. Lin, J. Liu, D. Guo, M. Ott, C. L. Zitnick, J. Ma, and R. Fergus. Biological structure and function emerge from scaling unsupervised learning to 250 million protein sequences. *Proceedings of the National Academy of Sciences*, 118(15):e2016239118, 2021. doi: 10.1073/pnas.2016239118.

J. Shi and J. Malik. Normalized cuts and image segmentation. *IEEE Transactions on Pattern Analysis and Machine Intelligence*, 22(8):888–905, 2000. doi: 10.1109/34.868688.

I. Sillitoe, N. Bordin, N. Dawson, V. P. Waman, P. Ashford, H. M. Scholes, C. S. M. Pang, L. Woodridge, C. Rauer, N. Sen, M. Abbasian, S. Le Cornu, S. D. Lam, K. Berka, I. H. Varekova, R. Svobodova, J. Lees, and C. A. Orengo. CATH: increased structural coverage of functional space. *Nucleic Acids Research*, 49(D1):D266–D273, 2021. doi: 10.1093/nar/gkaa1079.

M. Šošić and M. Šikić. Edlib: a C/C++ library for fast, exact sequence alignment using edit distance. *Bioinformatics*, 33(9):1394–1395, 2017. doi: 10.1093/bioinformatics/btw753.

M. Steinegger and J. Söding. MMseqs2 enables sensitive protein sequence searching for the analysis of massive data sets. *Nature Biotechnology*, 35(11):1026–1028, 2017. doi: 10.1038/nbt.3988.

J. Su, C. Han, Y. Zhou, J. Shan, X. Zhou, and F. Yuan. SaProt: Protein language modeling with structure-aware vocabulary. In *The Twelfth International Conference on Learning Representations (ICLR)*, pages 6987–7009, 2024. OpenReview https://openreview.net/forum?id=6MRm3G4NiU.

M. van Kempen, S. S. Kim, C. Tumescheit, M. Mirdita, J. Lee, C. L. M. Gilchrist, J. Söding, and M. Steinegger. Fast and accurate protein structure search with Foldseek. *Nature Biotechnology*, 42(2):243–246, 2024. doi: 10.1038/s41587-023-01773-0.

M. Varadi, D. Bertoni, P. Magana, U. Paramval, I. Pidruchna, M. Radhakrishnan, M. Tsenkov, S. Nair, M. Mirdita, J. Yeo, O. Kovalevskiy, K. Tunyasuvunakool, A. Laydon, A. Žídek, H. Tomlinson, D. Hariharan, J. Abrahamson, T. Green, J. Jumper, E. Birney, M. Steinegger, D. Hassabis, and S. Velankar. AlphaFold Protein Structure Database in 2024: providing structure coverage for over 214 million protein sequences. *Nucleic Acids Research*, 52(D1):D368–D375, 2024. doi: 10.1093/nar/gkad1011.

J. Xu and Y. Zhang. How significant is a protein structure similarity with TM-score = 0.5? *Bioinformatics*, 26(7):889–895, 2010. doi: 10.1093/bioinformatics/btq066.

C. Zhang, M. Shine, A. M. Pyle, and Y. Zhang. US-align: universal structure alignments of proteins, nucleic acids, and macromolecular complexes. *Nature Methods*, 19(9):1109–1115, 2022. doi: 10.1038/s41592-022-01585-1.

Y. Zhang and J. Skolnick. TM-align: a protein structure alignment algorithm based on the TM-score. *Nucleic Acids Research*, 33(7):2302–2309, 2005. doi: 10.1093/nar/gki524.
